# Structural Backbones of Higher-Order Chromatin Architecture

**DOI:** 10.64898/2026.12.15.773462

**Authors:** Zhengyuan Huang, Joseph Duhamel, Sarah Golts, Emil Saucan, Paul Bogdan, Jillian Cwycyshyn, Cooper M. Stansbury, Chris Zelinka, Anthony Bloch, Walter Meixner, Peter Fraser, Indika Rajapakse

## Abstract

The long-read chromosome conformation capture method Pore-C detects interactions across multiple genomic loci simultaneously. However, identifying structurally important multi-way interactions and determining how they are reflected in single-cell measurements remain challenging. Here, we generated population-level and single-cell Pore-C data from F121-9 mouse embryonic stem cells and developed a hypergraph-based framework to extract structural backbones of higher-order chromatin architecture. In population Pore-C data, higher-order contacts accounted for nearly two-thirds of reads and 94% of the clique-expanded map, which closely recapitulated existing bulk Hi-C structure. Keeping the higher-order structure intact, our backbone algorithm applies hypergraph-based measures—nonlinear singular vector centrality and poset-based Forman-Ricci curvature—to identify inter- and intra-chromosomal backbones that characterize the global importance and local connectivity of chromatin interactions. Inter-chromosomal backbone contacts exhibited elevated chromatin accessibility and enriched CTCF and RNA polymerase II occupancy, whereas intra-chromosomal backbone contacts showed stronger agreement with bulk Hi-C than matched controls. Notably, over 70% of intra-chromosomal backbones originated from reads spanning multiple chromosomes. Across independent mouse and human datasets, population-level backbones exhibited higher constituent locus-pair coverage than matched controls in every evaluated single cell, although exact recurrence of complete higher-order contacts remained rare. Finally, we used population-level backbones to guide augmentation of sparse, noisy single-cell Pore-C data. Together, this framework characterizes higher-order genome architecture directly from multi-way contacts and links single-cell chromatin organization to population-level structural backbones.

## 1 Introduction

The three-dimensional organization of the genome shapes the spatial relationships among chromosomal regions and provides a structural context for genome function [25, 26, 31]. Chromosome conformation capture methods, particularly Hi-C, have revealed genome organization across multiple scales, including chromosome compartments, topologically associating domains, and chromatin loops [9, 23, 33]. These features are typically characterized using matrices of pairwise contact frequencies. However, pairwise contacts alone cannot distinguish loci participating in the same multiway association from contacts arising in separate molecular configurations. Understanding higher-order genome organization therefore requires both experimental measurements that retain multi-locus associations and analytical methods that characterize their collective structure.

Methods including genome architecture mapping (GAM), split-pool recognition of interactions by tag extension (SPRITE), and Pore-C have expanded the study of chromatin organization beyond pairwise contacts [3, 8, 30]. Pore-C combines proximity ligation with Oxford Nanopore long-read sequencing to identify multiple genomic fragments within individual DNA concatemers, enabling the detection of higher-order contacts within and between chromosomes [8, 44]. Such data can be naturally represented as a hypergraph, in which genomic loci are nodes and each observed chromatin contact is a hyperedge [10]. This representation preserves the grouping of genomic loci within individual contacts and allows chromatin interactions of different orders to be studied within a common mathematical framework.

Population Pore-C produces large hypergraphs containing millions of chromatin contacts of varying orders and frequencies. A central analytical challenge is to identify a small subset of structurally important contacts within these heterogeneous hypergraphs and determine whether their structural properties are associated with independently measured genomic features. While contact frequency provides a direct measure of how often a particular combination of loci is observed, it provides limited information about how that combination relates to the remaining chromatin interactions. For instance, an infrequently observed higher-order contact may involve loci that participate extensively in other chromatin interactions. Assessing the structural importance of a contact therefore requires consideration of both its constituent loci and their relationships with other contacts throughout the hypergraph.

Centrality and curvature provide two complementary descriptions of hypergraph structure. Nonlinear singular vector centrality (NSVC) assigns mutually reinforcing scores to nodes and hyperedges, measuring their global prominence within the hypergraph [36]. Poset-based Forman–Ricci curvature (FRC) characterizes local geometry through connectivity and inclusion relationships among nodes and hyperedges [12, 40]. We combine these measures to define a *structural backbone*, comprising a subset of population contacts that satisfy both centrality and curvature criteria. Since these structural scores are calculated directly from the topology of the Pore-C hypergraph, independent measurements of chromatin accessibility, protein occupancy, transcriptional activity, and histone modifications can be used to examine the biological properties associated with the extracted backbone.

The relationship between population-level chromatin structure and its organization in individual cells presents a further challenge. Single-cell Hi-C, scSPRITE, and scNanoHi-C have enabled the investigation of chromatin architecture and its variability at cellular resolution [1, 22, 27, 32]. However, incomplete sampling and technical variability limit the detection of individual higher-order contacts. As contact order increases, observing the same complete combination of genomic loci in an individual cell becomes increasingly difficult. Nevertheless, subsets of these loci may be observed together across multiple contacts within the same cell. This raises the question of whether the constituent locus pairs of population backbone contacts are more frequently observed in individual cells than those of comparable non-backbone contacts, even when the complete higher-order configurations rarely recur.

In this work, we generated population and single-cell Pore-C data from hybrid F121-9 mouse embryonic stem cells (mESCs) and developed a hypergraph-based framework for extracting structural backbones of higher-order chromatin architecture. We first compared population Pore-C with publicly available Hi-C reference maps and characterized the distribution of higher-order chromatin contacts. We then identified inter- and intra-chromosomal backbones and examined their relationships with genomic functions, chromatin compartments, and pairwise contact frequencies. To investigate the generalizability of our framework and the relationship between population backbones and single-cell chromatin organization, we extended our analysis to F15 mESCs and human GM12878 cells using independent Pore-C and scNanoHi-C datasets. Finally, we explored the use of population structural backbones to guide the augmentation of sparse and noisy single-cell Pore-C measurements. Together, these analyses provide a mathematical framework for characterizing higher-order chromatin architecture and relating its population-level structural organization to chromatin interactions observed in individual cells.

## 2 Results

### 2.1 Pore-C Identifies Higher-Order Chromatin Interactions In mESCs

To characterize higher-order chromatin interactions in mouse embryonic stem cells (mESCs), we performed population Pore-C on hybrid F121-9 cells. Following *in situ* digestion with NlaIII and proximity ligation, we sequenced the resulting DNA concatemers on the Oxford Nanopore platform and mapped the fragments from each read to the mouse genome [8, 10] (Figure 1a). After assigning the fragments to genomic bins, we refer to the set of distinct loci in a read as its *support* and the number of loci in the support as the *contact order*. Multiple fragments mapping to the same locus contribute once to the contact order. We classify contacts involving three or more loci as higher order. We define the *multiplicity* of a support as the number of reads with that support.

**Figure 1:**
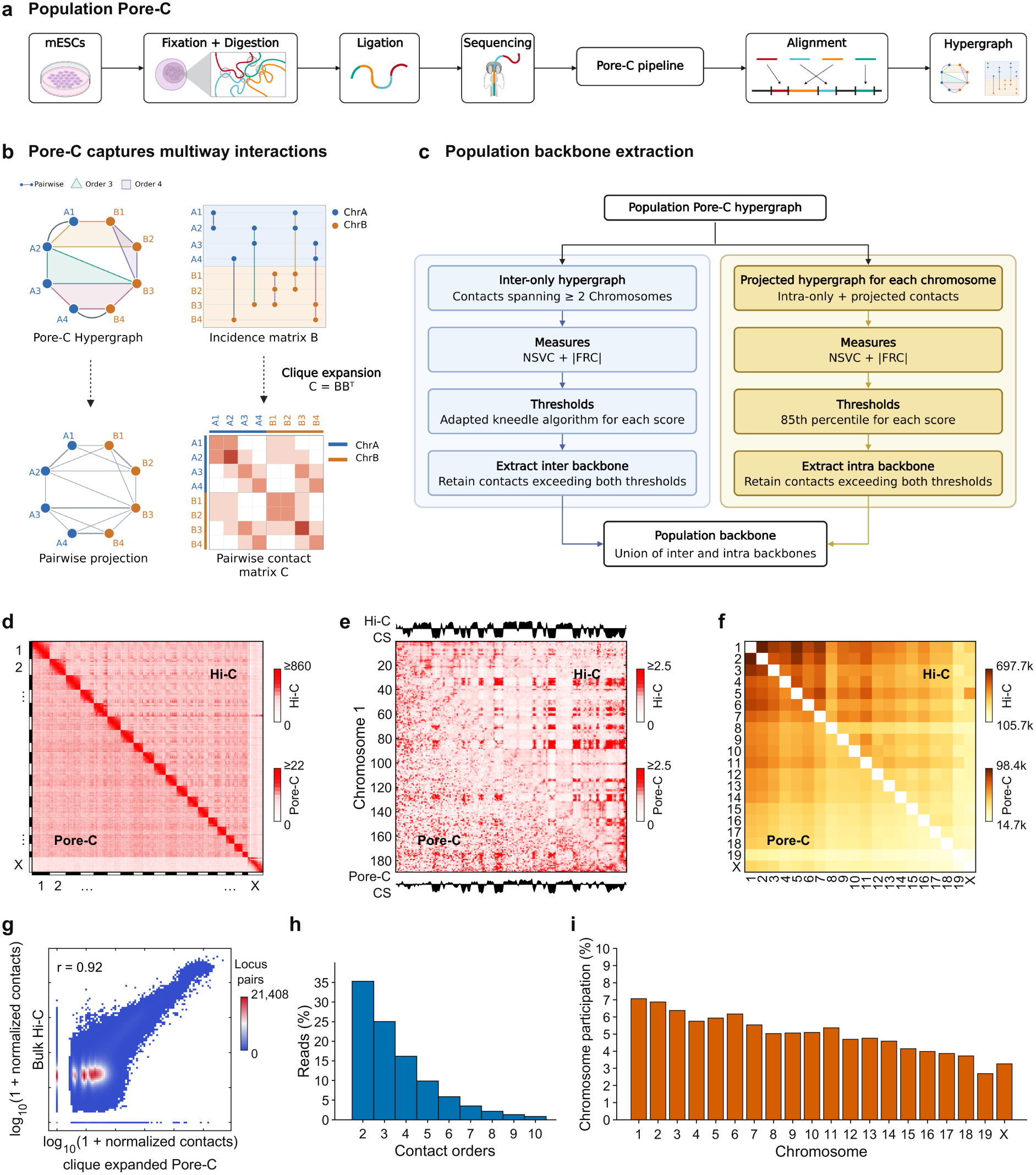
Population Pore-C And Backbone Extraction. **a**, Population Pore-C workflow. **b**, Multiway and pairwise representations of Pore-C [10]. Blue and orange distinguish chromosomes. **c**, Population backbone extraction. **d–f**, Parental i8 Hi-C above and F121-9 Pore-C below the diagonal. **d**, Genome-wide 1-Mb counts on a log_2_(*C* + 0.5) scale capped at each triangle’s 99th percentile. **e**, Chromosome 1 observed/expected maps with compartment scores (CS). **f**, Inter-chromosomal counts in thousands on separate linear scales. **g**, Off-diagonal ICE counts on log_10_(1 + *x*) axes. Pearson *r* uses untransformed counts. Color denotes the number of locus pairs. **h**, Contact-order distribution at 1 Mb. **i**, Share of inter-chromosomal participations, counting each chromosome once per read.

We obtained 2,756,467 contact records covering 97.62%, 97.54%, and 97.33% of genomic bins at resolutions of 1 Mb, 100 kb, and 10 kb, respectively. At 1 Mb, we filtered loci according to the number of reads in which each occurred (locus degree). We retained reads of order two through ten with a median mapping quality of at least 30 (Methods 4.4). Since chromosome X had lower coverage than the autosomes, we determined its lower coverage cutoff separately. The chromosome-specific cutoff retained 164 of 167 chromosome X loci, compared with eight under the genome-wide cutoff. The filtered data contained 1,900,112 reads over 2,491 loci. The median contact order was three, with 1,229,914 reads involving three or more loci (Figure 1h).

We represented the Pore-C data as a hypergraph in which each locus is a node and each read is a hyperedge [10]. In the incidence matrix *B*, each column identifies the loci observed together on one read (Figure 1b). To compare Pore-C with Hi-C, we constructed the pairwise contact matrix by clique expansion. Each read of order *k* contributes one count to each of its 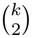 locus pairs. The off-diagonal entries of *BB*^T^ give the resulting contact frequencies. For instance, the fourth-order contact in Figure 1b contributes six pairs. Observing each pair on a separate read would give the same off-diagonal counts but six columns in the incidence matrix instead of one.

In the filtered population data, higher-order contacts accounted for 64.73% of reads and contributed 10,970,226 of the 11,640,424 pairwise observations (94.24%) in the expanded map. Each observation here represents one occurrence of a locus pair on a read.

We compared the clique-expanded Pore-C map with pooled bulk Hi-C from the parental i8 line derived from F121-9 [7] (Methods 4.5 and Supplementary Figure S1). At 1 Mb resolution, the two assays showed similar contact patterns within and between chromosomes (Figure 1d,f). We matched 2,490 of the 2,491 Pore-C loci to Hi-C. After iterative correction (ICE) [15], the Pearson correlation across 3,098,805 off-diagonal locus pairs was *r* = 0.92 (Figure 1g). Filtering had a larger effect on the correlation of raw counts (*r* = 0.10 before and 0.91 after filtering) than on ICE-normalized counts (*r* = 0.89 and 0.92, respectively) (Supplementary Figure S2a–f).

We further examined chromatin compartmentalization using the observed/expected (O/E) contact maps [23]. On chromosome 1, regions of elevated contact frequency relative to expectation occurred at similar positions in both assays (Figure 1e). Compartment scores were correlated across the 189 matched chromosome 1 loci (*r* = 0.90) and genome-wide (*r* = 0.84) (Supplementary Figure S2d,g–i).

### 2.2 Structural Backbones Of Higher-Order Chromatin

We next asked whether a small subset of structurally important contacts could be identified from the organization of the Pore-C hypergraph alone. Read multiplicity identifies contacts observed frequently in the population. A contact observed only once, however, may connect loci that participate in many other contacts. To examine how each contact is related to the rest of the hypergraph, we used two hypergraph-based measures, nonlinear singular vector centrality (NSVC) and Forman–Ricci curvature (FRC) (Figure 1c).

NSVC assigns centrality scores to loci and contacts simultaneously [36]. A locus receives a high score when it participates in highly scored contacts. In turn, the centrality of a contact depends on the scores of its constituent loci. The choice of functions in NSVC determines how these scores are combined (Methods 4.7). For example, Max NSVC emphasizes the most central locus in a contact, whereas the Power function used here allows several loci of comparable centrality to contribute to the contact score.

FRC describes the local geometry of the hypergraph through inclusion relationships among the observed contacts and their constituent loci [12, 40]. Consider a pair {*i, j*} and a third-order contact {*i, j, k*} observed on separate reads. The pair is a subset of the third-order contact. We represent this inclusion by joining the two contacts in the diagram of the partially ordered set. If the pair occurs only through clique expansion of the third-order contact, there is no separate pairwise hyperedge to include in the curvature calculation (Supplementary Section A.3). For each locus or contact, we averaged the signed curvatures of its incident edges in the associated complex and took the absolute value of this mean, denoted by |FRC| (Methods 4.8). We calculated both scores separately for contacts between chromosomes and for contacts within each chromosome. A read spanning several chromosomes entered the inter-chromosomal hypergraph with all of its loci. The same read could also contain two or more loci on a given chromosome. We retained this subset as a hyperedge in the corresponding intra-chromosomal (cis) hypergraph. Reads confined to one chromosome entered its hypergraph intact. In each hypergraph, we assigned one unweighted hyperedge to each read, retaining separate observations of the same support.

We refer to the contacts exceeding both the NSVC and |FRC| thresholds in a given hypergraph as its *structural backbone*. For the inter-chromosomal hypergraph we determined a cutoff from the knee of each ranked score distribution. For the cis hypergraphs we determined the two thresholds separately on each chromosome using the 85th percentiles of the scores (Methods 4.9). This definition concerns the position of a contact in the measured hypergraph and places no requirement on how often the same contact occurs across cells.

### 2.3 Inter-Chromosomal Backbone Aligns with Biological Functions

Of the 1,900,112 filtered population Pore-C reads, 1,483,926 (78.10%) involved more than one chromosome. All 19 autosomes and chromosome X participated in these contacts (Figure 1i). We first examined the relationship between the structural scores of the 2,491 loci in the inter-chromosomal hypergraph and their genomic functions. We compared the four forms of NSVC (Linear, Log–exp, Power, and Max) and |FRC| with gene number, RNA-seq signal, chromatin accessibility, CTCF and RNA polymerase II (Pol II) occupancy, and the histone modifications H3K27ac and H3K27me3 (Figure 2a,b).

**Figure 2:**
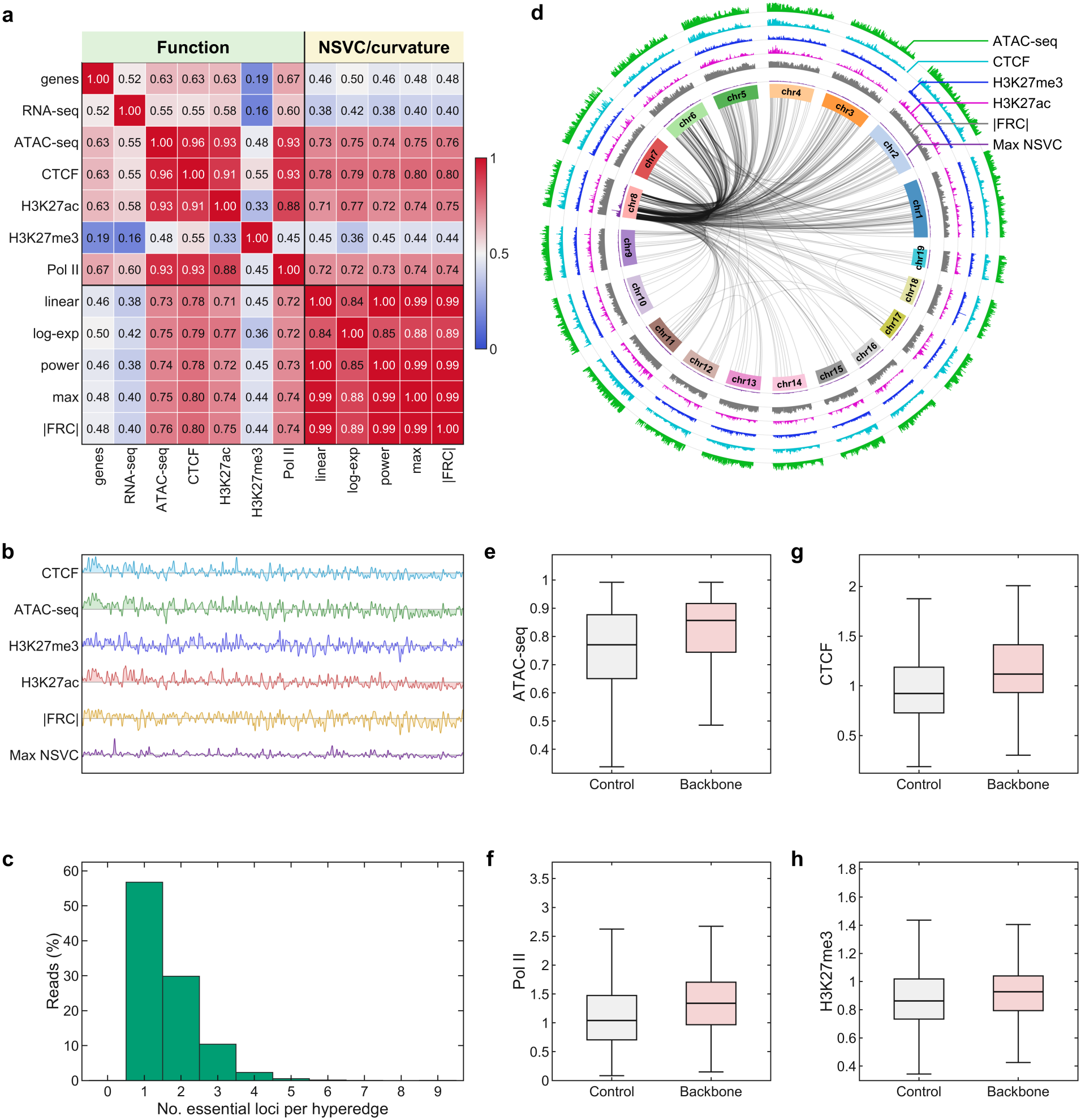
Inter-Chromosomal Backbone Of Higher-Order Chromatin Structure. **a**, Spearman correlations between genomic features and structural scores of loci in the inter-chromosomal hypergraph. *Genes* gives the gene count per 1-Mb bin. NSVC functions are Linear, Log–exp, Power, and Max. RNA-seq and ATAC-seq use replicate 2. **b**, Genome-wide tracks of CTCF, ATAC-seq, H3K27me3, H3K27ac, absolute FRC, and Max NSVC. Horizontal baselines mark medians. **c**, Essential loci per backbone read. These loci exceed the 90th percentiles of both Max NSVC and absolute FRC. **d**, Circos plot of the 500 most frequent inter-chromosomal pairs in the autosomal backbone. Tracks show Max NSVC, absolute FRC, H3K27ac, H3K27me3, CTCF, and ATAC-seq from inside to outside. Chromosome X is omitted only from the display. **e–h**, Maximum signal per read for ATAC-seq replicate 3 (**e**), Pol II (**f** ), CTCF (**g**), and H3K27me3 (**h**). Each comparison includes 37,845 matched pairs. Boxes show medians and interquartile ranges. Whiskers extend to observations within 1.5 interquartile ranges. Outlier markers are omitted.

Linear, Power, and Max NSVC gave similar rankings of the loci, with pairwise Spearman correlations exceeding 0.98. The correlation between Max NSVC and |FRC| was *ρ* = 0.99. Among the genomic features examined, CTCF occupancy showed the strongest correlation with both Max NSVC and |FRC| (*ρ* = 0.80 for each). Chromatin accessibility measured by ATAC-seq showed a similar association (*ρ* = 0.75 and 0.76, respectively), followed by H3K27ac and Pol II (*ρ* = 0.74–0.75). The correlations with gene number (*ρ* = 0.48 for each) and RNA-seq signal (*ρ* = 0.40 for each) were weaker.

We next examined how often the two structural measures selected the same inter-chromosomal reads. Although Max NSVC and |FRC| ranked the loci similarly, the sets of contacts exceeding their respective thresholds differed considerably. Applying the adapted knee criterion to each distribution of contact scores [35] retained 125,616 reads by Max NSVC and 436,907 by |FRC| (Supplementary Section A.4). Their intersection defined an inter-chromosomal backbone of 39,165 reads (2.64% of the inter-chromosomal reads), representing 38,998 distinct supports.

To determine how the high-scoring loci were distributed among these contacts, we identified the 220 loci whose Max NSVC and |FRC| both exceeded their respective 90th percentiles. We refer to these loci as *essential loci* in Figure 2c. This designation refers to their structural scores. Although locus membership was not a selection criterion, all but one backbone read contained at least one such locus, and 43.27% contained two or more. Among the remaining inter-chromosomal reads, 68.92% contained none (Supplementary Figure S4b,e). The backbone also differed from the full inter-chromosomal hypergraph in contact order and chromosome composition. Third- and fourth-order contacts accounted for 40.11% and 28.60% of the backbone, respectively. The fraction of pairwise contacts decreased from 26.26% of all inter-chromosomal reads to 1.22% of the backbone (Supplementary Figure S4a,d). The most pronounced difference in chromosome representation occurred on chromosome 8. Of the 500 most frequent inter-chromosomal locus pairs shown in Figure 2d, 469 involved chromosome 8. At the level of individual reads, chromosome 8 occurred in 35,111 of 39,165 backbone reads (89.65%), compared with 15.19% of all inter-chromosomal reads. When each chromosome was counted once per participating read, chromosome 8 accounted for 29.57% of all chromosome participations in the backbone and 5.04% in the full inter-chromosomal hypergraph (Supplementary Figure S4g,h).

These differences in composition are important when comparing the genomic features of backbone and non-backbone contacts. A higher-order contact contains more loci at which a strong signal may occur, and the distribution of these signals varies across chromosomes. We therefore matched each backbone read to a non-backbone read of the same order involving the same set of chromosomes. We obtained 37,845 matched pairs and compared the maximum signal among the loci of each read for each genomic feature (Methods 4.10). The mean maximum signals for CTCF and Pol II in the backbone were 1.20 and 1.21 times the corresponding control values, respectively. The corresponding ratios ranged from 1.06 to 1.09 across the three ATAC-seq replicates and were 1.13 for H3K27ac and 1.06 for H3K27me3 (Figure 2e–h and Supplementary Figure S3). For all five RNA-seq tracks, the mean maximum signal was lower in the backbone, although the median within-pair difference was slightly positive (Supplementary Table S1). Thus, the association of the inter-chromosomal backbone with chromatin accessibility and protein occupancy persisted after matching for contact order and chromosome composition.

### 2.4 Intra-chromosomal Backbones Exhibit Greater Hi-C Agreement

Of the filtered Pore-C reads, 416,186 (21.90%) were confined to a single chromosome. Restricting the intra-chromosomal analysis to these reads would exclude contacts between loci on the same chromosome whenever a read also contained a locus on another chromosome. To address this, we projected each Pore-C read onto the chromosomes it involved and kept each projection containing at least two distinct loci (Methods 4.6).

Figure 3a illustrates this construction using a fifth-order Pore-C read example. In this example, three loci lie on chromosome 1 in the bins beginning at 58, 127, and 175 Mb. The other two lie on chromosomes 7 and 11. The read is projected to a third-order contact in the chromosome 1 hypergraph and no additional contact to either of the other chromosomes. The projected contact shares the 127-Mb locus with a fourth-order contact observed entirely on chromosome 1 along with pairwise contacts connecting some of their constituent loci. Both the third- and fourth-order contacts were selected in the chromosome 1 backbone.

**Figure 3:**
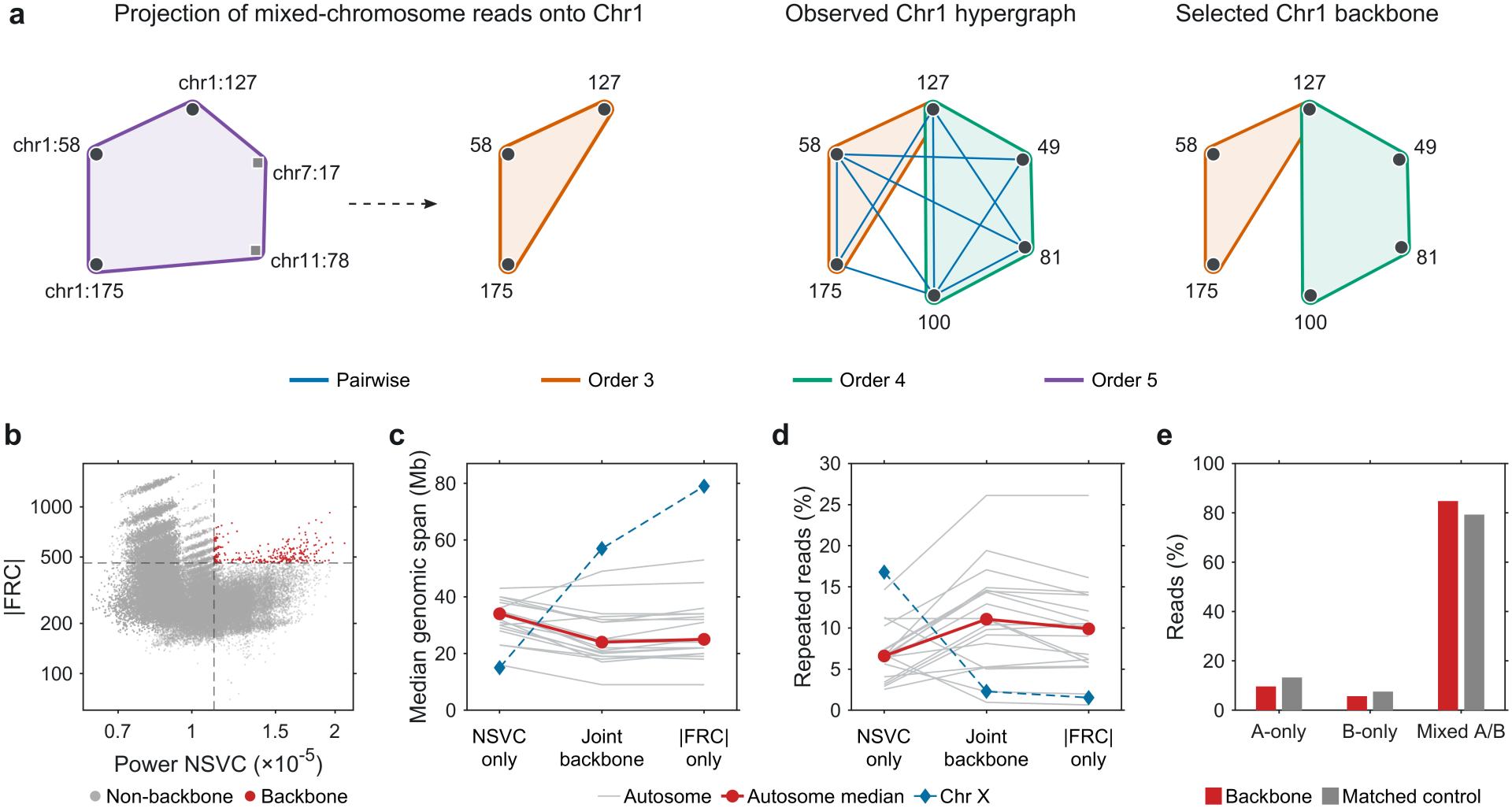
Intra-chromosomal Backbones Of Population Pore-C. **a**, A mixed-chromosome read, its projection onto chromosome 1, and a subset of observed and selected contacts. Numbers denote 1-Mb bin starts in megabases. Colors indicate contact order. **b**, Power NSVC and absolute mean FRC for 106,304 chromosome 1 projections on logarithmic axes. Dashed lines indicate the 85th percentiles. Red points mark the 311 selected projections. **c**,**d**, Median genomic span and percentage of repeated observations for selections of the same size and composition. Gray lines connect results for each autosome. Red lines indicate autosomal medians and blue diamonds indicate chromosome X. **e**, Compartment composition of 249 matched chromosome 1 backbone projections and their controls using parental i8 Hi-C.

On chromosome 1, the 36,091 intact reads and 70,213 projections of mixed-chromosome reads gave a total of 106,304 hyperedges. We calculated Power NSVC and |FRC| on this hypergraph and determined the 85th percentile of each score across all contact orders (Figure 3b). Each threshold retained 15,946 projections separately. Only 311 projections exceeded both thresholds, including 215 derived from mixed-chromosome reads. Thus, the intersection of the two criteria retained 0.29% of the chromosome 1 projections.

Across chromosomes 1–19 and X, the 416,186 intact reads and 856,424 projections of mixed-chromosome reads yielded 1,272,610 eligible hyperedges. Applying the same rule separately to each chromosome selected 13,280 projections (1.04%), representing 11,699 distinct supports. Although 68.45% of the eligible projections were pairwise, all selected projections contained at least three loci. Orders four through six accounted for 70.17% of the selection (Supplementary Figure S5a). Varying both thresholds from the 75th to 85th and 95th percentiles smoothly reduced the median fraction of backbone reads retained per chromosome from 3.01% to 1.14% and 0.13%, respectively (Supplementary Figure S5b).

Mixed-chromosome reads accounted for 9,528 of the 13,280 selected intra-chromosomal projections (71.75%). Three reads contributed a selected projection to two chromosomes each. We traced the selected projections back to 13,277 original reads, of which only 462 also belonged to the inter-chromosomal backbone. Combining the two backbones by read identifier therefore gave 51,980 distinct population reads (Supplementary Section A.5). As in the chromosome 1 example, most mixed reads contributing to an intra-chromosomal backbone were identified through the organization of their loci within a chromosome.

To examine the contribution of each score, we compared the joint selection with contacts selected by Power NSVC alone or by |FRC| alone. We selected equal numbers of projections for each chromosome, contact order, and origin of the read (intact or mixed). We defined genomic span as the distance between the two outermost loci of a contact. We calculated the median span on each chromosome. The median across the 19 autosomes was 34 Mb for centrality alone, 25 Mb for curvature alone, and 24 Mb for the joint selection (Figure 3c). Chromosome X showed a different pattern, with corresponding spans of 15, 79, and 57 Mb.

We also examined how often different reads connected the same set of loci. For a support observed on three reads, for example, we counted the second and third observations as repeats. The median percentage of repeated observations across autosomes was 6.60% for centrality alone, 9.89% for curvature alone, and 11.07% for the joint selection (Figure 3d). When we further matched the projections for exact genomic span, the median percentages across all chromosomes were 8.86%, 10.60%, and 10.72%, respectively (Supplementary Figure S5c). The joint selection and curvature alone thus retained similar fractions of repeated observations at comparable spans.

We next asked whether the cis backbone preferentially connected loci assigned to different chromatin compartments. Using the parental i8 Hi-C compartment scores, we classified each contact as A-only, B-only, or mixed A/B. On chromosome 1, we identified controls for 249 of the 311 selected projections after accounting for contact order, span, origin, multiplicity, and locus coverage (Supplementary Section A.5). Of these backbone projections, 84.74% connected loci from both compartments, compared with 79.26% of controls (Figure 3e). We observed the same trend on chromosome 1 using compartment assignments from pooled F1 2-1 single-cell Hi-C and conventional F121-6 bulk Hi-C. Across the genome, however, only seven of the 20 chromosomes showed a higher fraction of mixed A/B contacts in the backbone using i8. The median difference was −3.02 percentage points for i8, −2.98 for F1 2-1, and −4.11 for F121-6 (Supplementary Figure S5d). Thus, the increase in A/B mixing on chromosome 1 did not extend to most chromosomes.

Finally, we examined how the choice of centrality function affected agreement with Hi-C. For each NSVC function, we repeated the joint selection with |FRC| and constructed pairwise contact maps for the selected projections and their matched controls. Here we matched chromosome, contact order, span interval, and origin of the read (Methods 4.11). We calculated Pearson correlations over all off-diagonal locus pairs on each chromosome, including pairs at long genomic separations.

With Power NSVC, 10,801 projections per group could be matched. The median chromosome-wise correlations for the backbone and controls were 0.724 and 0.639 with parental i8 Hi-C, 0.716 and 0.631 with pooled F1 2-1 Hi-C, and 0.724 and 0.656 with conventional F121-6 Hi-C, respectively. For each reference, the backbone had higher correlations on 18 of 20 chromosomes, with chromosomes 19 and X as the exceptions (Supplementary Figure S7a,b and Supplementary Table S2). Linear NSVC gave similar results. With Log–exp and Max NSVC, the matched controls had higher median correlations than the backbone. The functions also differed in the orders of contacts selected. For example, Log–exp selected only pairwise contacts in F121-9. All five sets of Power exponents examined gave positive median differences in correlation with each reference (Supplementary Figure S7c). We used these comparisons to guide the choice of Power NSVC for the cis backbone. We then held the exponents and the two percentile thresholds fixed when applying the procedure to independent datasets.

### 2.5 Single-Cell Data Reveal Shared Features Of The Chromatin Backbone

To examine how often higher-order backbone contacts recurred in individual cells, we analyzed two independent scNanoHi-C datasets reported by Li *et al*. [22]. We constructed an intra-chromosomal backbone for each cell line and reserved a separate set of cells from the same line for comparison. Since the constituent pairs of a higher-order contact can occur on separate reads, we assessed both the recurrence of the complete contact on a single read and the fraction of its constituent pairs observed in each cell.

In F15 mESCs, we pooled 96 cells from one scNanoHi-C library to construct the hypergraph and reserved 192 cells from two other libraries for comparison (Figure 4a–d). This allowed us to examine recurrence across libraries prepared using the same assay. In the human lymphoblastoid cell line GM12878, we combined 21 bulk Pore-C runs across the DpnII, HindIII, and NlaIII libraries [8] and compared the resulting backbone with 24 scNanoHi-C cells (Figure 4e–h). This second comparison examined whether contacts identified by population Pore-C could also be detected by a different assay.

**Figure 4:**
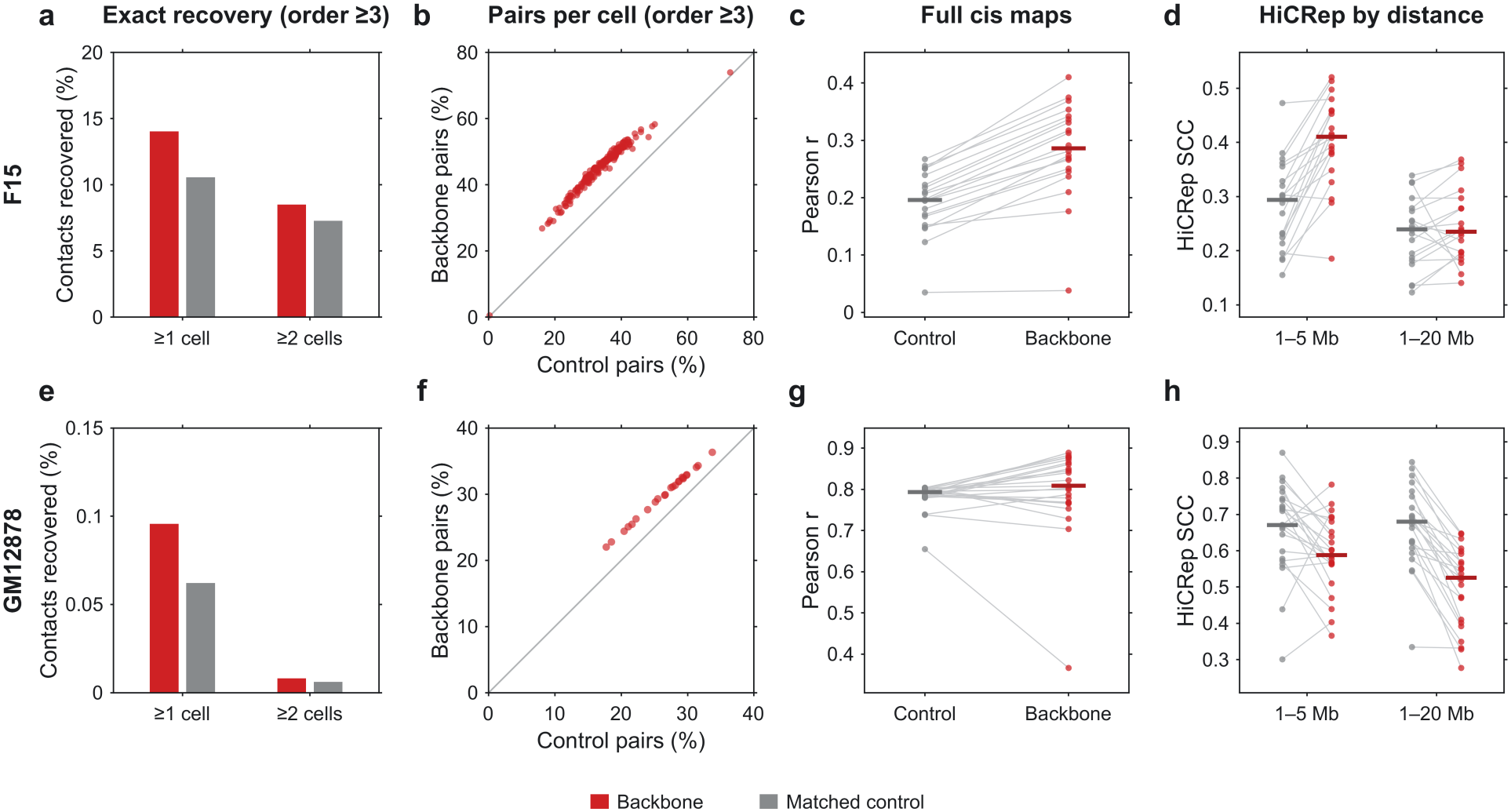
Comparison Of Intra-chromosomal Backbones With Independent Single Cells. **a–d**, Pooled F15 scNanoHi-C backbone compared with 192 cells from separate libraries. **e–h**, GM12878 bulk Pore-C backbone compared with 24 scNanoHi-C cells. **a**,**e**, Percentage of matched multiway supports observed as an identical chromosome projection on a single molecule in at least one or at least two test cells. **b**,**f**, Mean fraction of pairs within multiway supports observed in each cell. Pairs can occur on different molecules. The diagonal denotes equal fractions. **c**,**g**, Pearson correlations of the complete cis maps with the pooled test maps for each chromosome. **d**,**h**, HiCRep stratum-adjusted correlation coefficients (SCC) [41] over the indicated genomic separations. Map comparisons use all matched orders. Lines join results for one chromosome, each summarized over 30 draws. Horizontal bars show medians across 20 mouse or 23 human chromosomes.

Applying the chromosome-specific 85th-percentile thresholds for Power NSVC and |FRC| retained 31,220 of 2,003,156 cis projections in F15 and 1,677,850 of 65,628,088 in GM12878. For the single-cell comparisons we grouped reads with identical supports and considered contacts of order three or higher. A contact observed frequently in the population or composed of well-covered loci may be easier to detect in individual cells. We therefore compared backbone and non-backbone supports matched for chromosome, contact order, multiplicity, genomic span, and locus coverage (Methods 4.12). We found eligible controls for 1,283 of 2,261 multiway backbone supports in F15 and 1,078,768 of 1,085,148 in GM12878. We therefore assessed recurrence in the subset of multiway contacts for which controls were available.

We first asked how often a complete backbone contact recurred. An exact match required a single read from a test cell to contain the same set of loci on the chromosome under consideration. In F15, 180 of the 1,283 matched backbone supports (14.03%) were observed in at least one test cell, compared with 10.56% of controls. When we required an observation in at least two cells, these percentages decreased to 8.50% and 7.27%, respectively (Figure 4a). In GM12878, 1,032 of 1,078,768 backbone supports (0.096%) were observed in at least one cell, compared with 0.062% of controls. Fewer than 0.01% of supports in either group were observed in two or more cells (Figure 4e).

Exact recurrence depended strongly on contact order (Supplementary Table S3). In both datasets, third-order contacts were the most likely to recur, with a slightly higher fraction for controls. Fourth-order contacts accounted for most of the difference favoring the backbone. In F15, 8.43% of the fourth-order backbone supports recurred in at least one cell, compared with 3.84% of controls. The corresponding percentages in GM12878 were 0.543% and 0.345%. None of the matched backbone supports of order six or higher recurred intact in the test cells.

We then asked what fraction of the constituent pairs of each multiway contact could be detected in a cell across all of its reads. For example, a cell containing {*i, j*} and {*j, k*} on separate reads contains two of the three pairs in {*i, j, k*}. Its pair coverage for this support is 2*/*3, even in the absence of a read containing all three loci. We calculated this fraction for each matched support and averaged the fractions within each cell, giving each backbone support equal weight.

Mean pair coverage was higher for the backbone in all 192 F15 cells and all 24 GM12878 cells (Figure 4b,f). The averages across cells were 45.00% for the backbone and 33.61% for controls in F15, and 29.86% and 26.43%, respectively, in GM12878. The distinction between exact recurrence and pair coverage was particularly evident for the 244,719 matched sixth-order backbone supports in GM12878. Although none recurred intact, an average of 28.31% of their constituent pairs was observed per cell, compared with 25.24% for controls (Supplementary Table S3).

Two contacts spanning the same genomic distance can differ in how closely their internal loci are spaced. We therefore repeated the comparison after additionally matching the shortest distance between consecutive loci in each support. The difference in pair coverage decreased from 11.39 to 10.06 percentage points in F15 and from 3.43 to 1.16 percentage points in GM12878 (Supplementary Section B). The GM12878 comparison was therefore more sensitive to the spacing of nearby loci.

Finally, we examined whether the frequencies of the constituent pairs also agreed with those measured in the pooled test cells. For this comparison, we included matched contacts of all orders, retained their read multiplicities, and constructed chromosome-specific pairwise maps. The median Pearson correlation with the pooled test map was higher for the backbone than for controls in both F15 (*r* = 0.286 versus 0.196) and GM12878 (*r* = 0.809 versus 0.793) (Figure 4c,g).

Contact frequency generally decreases with genomic separation, which can contribute to the correlation between two cis maps. We therefore used HiCRep [41] to compare locus pairs at the same genomic separation. HiCRep combines the correlations across separations into a stratum-adjusted correlation coefficient (SCC). In F15, the backbone had higher SCCs on 18 of 20 chromosomes at 1–5 Mb, with median values of 0.411 for the backbone and 0.294 for controls. Over 1–20 Mb, the two medians were similar (0.235 and 0.239). In GM12878, the median SCCs were lower for the backbone than for controls at both 1–5 Mb (0.588 versus 0.671) and 1–20 Mb (0.526 versus 0.680) (Figure 4d,h). Across the two cell lines, the most consistent observation was the greater fraction of backbone pairs detected within individual cells. Agreement in the frequencies of pairs at comparable genomic distances varied with the cell line and the range of separations examined.

### 2.6 Backbone-guided Augmentation of scPore-C

We next examined how the population backbone could be used to interpret sparse single-cell Pore-C (scPore-C) measurements. We generated scPore-C data from the same F121-9 mESC line used for population Pore-C (Supplementary Figure S8a). After aligning the single-cell data to the 2,491 population loci and removing duplicate reads within each cell, we retained 16,260,070 reads from 380 cells in four batches (o1–o4). The median numbers of filtered reads per cell were 132,739, 655, 26,890, and 4,124, respectively. On average, each locus was detected in 57.51% of cells (Supplementary Figure S8d,h).

Pooling the single cells revealed similarities to population Pore-C at the level of whole chromosomes. Across the 190 chromosome pairs, the Pearson correlation between the log-transformed pair counts in the two datasets was *r* = 0.972 (Supplementary Figures S8b,c and S6d). The composition of individual reads differed substantially. Only 69,411 single-cell reads (0.43%) were confined to one chromosome, compared with 21.90% of population reads. Of the 63,295 distinct supports shared between the two datasets before chromosome projection, 62,567 were pairwise, 698 were third order, and 30 were fourth order. We found no shared complete supports above order four (Supplementary Figure S6a–c).

Given the variation in read depth, we asked whether differences between the chromosome-pair profiles of individual cells exceeded the variation expected from sampling the same cell twice. For each of 237 cells with sufficient coverage, we sampled two disjoint sets of 456 distinct inter-chromosomal supports and calculated the Hellinger distance between their chromosome-pair distributions. We compared this distance with that obtained from equally sized samples from two different cells in the same batch (Supplementary Section C.4). For 235 of 237 cells, the median of the 50 paired differences (between-cell minus within-cell distance) was positive (Supplementary Figure S6e). In batch o4, for example, the median distance was 0.294 within cells and 0.319 between cells. These differences in the observed profiles can include both biological and cell-specific technical variation.

Batch o4 had the largest median fraction of reads confined to a single chromosome (2.83%) (Supplementary Figure S8e–g). We selected the 34 of 96 cells in this batch with at least 10,000 filtered reads to illustrate backbone-guided augmentation. Since a mixed-chromosome read can contribute a cis contact, we applied the same chromosome projection used for population Pore-C. The 34 cells contained 55,727 cis projections, corresponding to 40,372 distinct supports when counted separately within each cell. Of these, 36,262 (89.82%) were pairwise. Thus, even in these relatively well-covered cells, much of the available information about a candidate multiway contact came from smaller groups of loci.

We considered the 11,699 distinct supports of the F121-9 population cis backbone as candidates for each cell. A candidate was eligible if at least half of its loci had been observed in the cell and no single read in that cell already contained all of its loci. We ranked candidates of the same order using two scores (Methods 4.14). The population score summarized the centrality and absolute curvature of a contact. To obtain the cell score, we masked each member locus in turn and used an attention-based model trained on observed scPore-C reads to predict the masked locus from the other members and the cell’s observed contacts. We gave the population and cell scores equal weight.

Figure 5a,b illustrates this procedure for cell o4b67, which contained 360,393 filtered reads. Within the chromosome 1 interval [161, 169) Mb, we observed 11 distinct pairwise contacts and one third-order contact. A sixth-order population contact joining the bins beginning at 162, 163, 164, 165, 166, and 167 Mb ranked 12th among the 500 sixth-order candidates considered for this cell. Nine of its 15 constituent pairs were already present in the cell. The proposed contact groups all six loci in one hyperedge and introduces six additional pairs. The new column in the incidence matrix distinguishes this proposed grouping from the smaller contacts observed experimentally.

**Figure 5:**
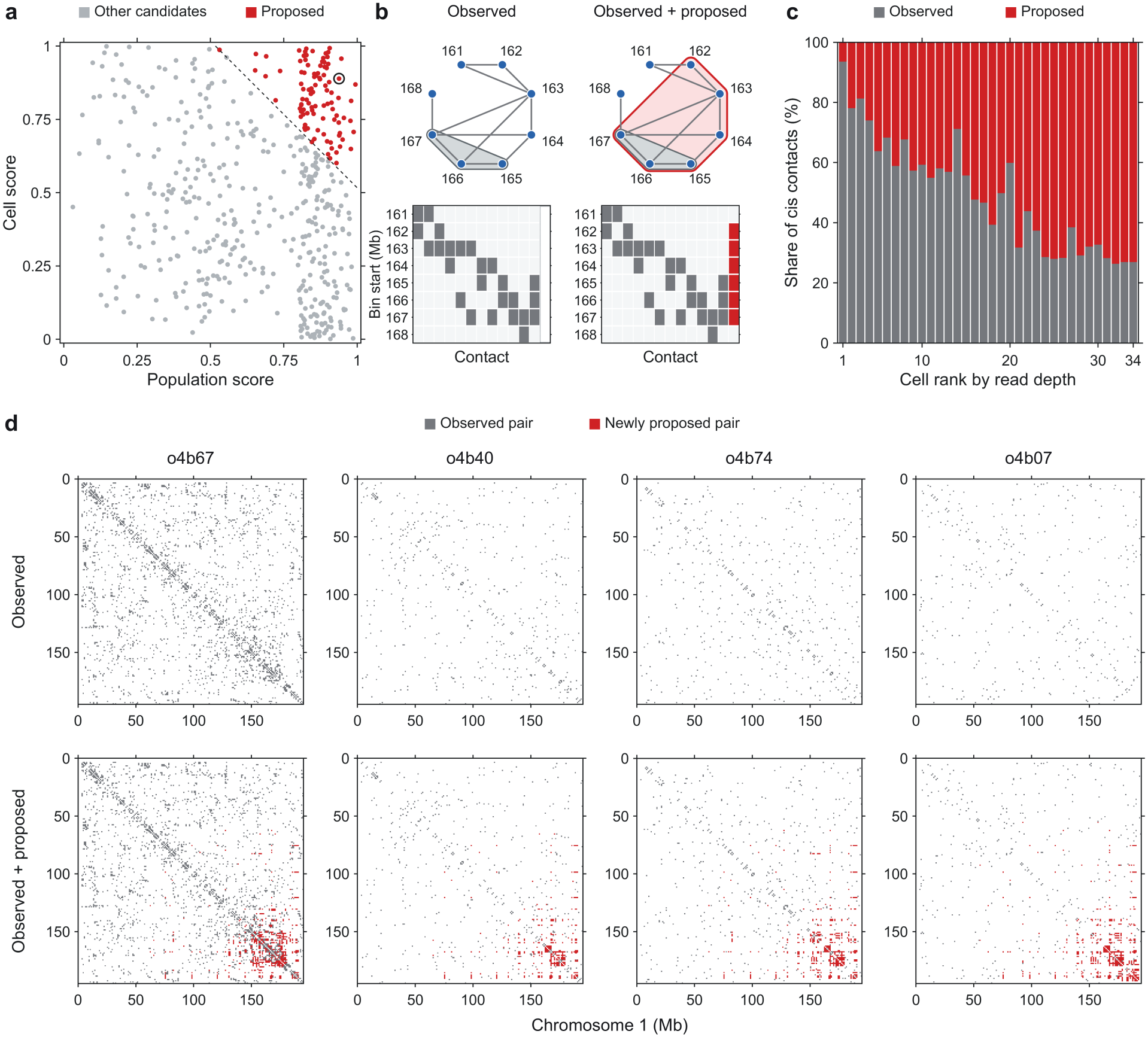
Population-Guided Proposals For Single-Cell Pore-C. **a**, Population and cell scores for 500 sixth-order candidates in o4b67. Red points show the 100 selected contacts. The dashed line lies between ranks 100 and 101. The circle marks the example in **b. b**, Observed contacts and the proposed contact in the chromosome 1 interval [161, 169) Mb, with their incidence matrices. Numbers give bin starts in megabases. **c**, Observed and proposed fractions of distinct cis supports per cell. Cells are ordered by decreasing filtered read count. **d**, Chromosome 1 maps for the four cells with the most reads. Gray denotes observed pairs. Red denotes pairs introduced by at least one proposed contact and absent from the observations.

Across the 34 cells, we retained 25,096 proposals representing 2,222 distinct population supports. Each cell reached the limit of 100 proposals per order for orders three through nine. Only 39 tenth-order supports were available in the population backbone. Consequently, the number of proposals varied little across cells (734–739), whereas the number of distinct observed cis supports ranged from 263 to 10,757. Proposals accounted for 6.4–73.6% of the combined supports and outnumbered observations in 18 cells (Figure 5c).

The chromosome 1 maps for the four cells with the most reads illustrate which locus pairs were added by the proposed contacts (Figure 5d). In o4b67, for example, 24 chromosome 1 proposals introduced 292 pairs in addition to the 1,285 observed pairs. We kept proposed contacts separate from the measurements throughout the analysis. The number of additions reflects the limit imposed at each order, and the o4 cells also contributed to model training. The resulting rankings identify candidate contacts for individual cells. Establishing which of these configurations occurred would require independent measurements.

## 3 Discussion

A genomic region may participate in many higher-order chromatin contacts even if its partners vary from cell to cell. Our findings suggest two possible interpretations of what a population backbone captures. Some groups of loci may repeatedly come together as a unit. Others may share a preference for the same nuclear environment, with different subsets of loci coming together in individual cells.

Using SPRITE in mouse embryonic stem cells, Quinodoz *et al*. [30] showed that transcriptionally active regions from different chromosomes preferentially associated near nuclear speckles, whereas inactive regions clustered around nucleoli. The enrichment of accessible chromatin and RNA polymerase II (Pol II) in our inter-chromosomal backbone suggests that nuclear speckles may contribute to the spatial organization of some backbone contacts. One way to test this hypothesis would be to examine whether backbone loci from different chromosomes occur near the same speckle more often than equally active regions outside the backbone.

In previous work using human Pore-C data, Dotson *et al*. [10] identified candidate transcription clusters by requiring accessible chromatin at every participating locus and Pol II occupancy at one or more loci. In our study, both features were enriched among contacts selected solely on the basis of hypergraph structure. A single locus can account for the maximum signal on a read, and the relationship with RNA abundance was less consistent. To determine whether this enrichment extends beyond a single active region, we could compare the transcriptional activity of its partners in backbone and non-backbone contacts involving that same region.

The enrichment of CTCF in the backbone is also open to several interpretations. In mouse embryonic stem cells, Hsieh *et al*. [14] found that most enhancer–promoter interactions and much of the transcriptional activity persisted shortly after depletion of CTCF or cohesin, despite substantial changes in chromatin folding. These findings illustrate how changes in chromosome structure can have limited immediate effects on transcription. In our study, CTCF occupancy may reflect the folding of the participating regions within their respective chromosomes. Whether CTCF also contributes directly to their association across chromosomes remains unknown.

The mixed-chromosome reads in Pore-C offer a way to investigate this relationship between intra- and inter-chromosomal organization. For example, a group of loci on chromosome 1 may appear together on several reads. Each read could include the same region of chromosome 7, or each could involve a different chromosome. Both arrangements produce identical pairs in the chromosome 1 contact map. By retaining the original reads, we can examine whether a particular configuration within a chromosome is preferentially associated with a particular partner on another chromosome.

Previous single-cell studies illustrate how the partners of a locus can vary. Using chromatin tracing, Bintu *et al*. [5] found that two genomic regions in spatial contact were generally more likely to contact a third region. Other loci appear to favor alternative configurations. For example, using scSPRITE in mouse embryonic stem cells, Arrastia *et al*. [1] observed fewer short-range contacts at *Nanog* and *Tbx3* in cells where the corresponding locus contacted a distant enhancer. Thus, interactions that appear together in a population map may either co-occur in individual cells or arise from different configurations across cells.

In the F15 and GM12878 scNanoHi-C data [22], individual cells captured a greater fraction of the pairs in backbone contacts than in matched controls, although complete higher-order contacts rarely recurred. Two cells can nevertheless capture the same fraction of pairs and have few pairs in common. In GM12878, the difference in pair coverage also narrowed when we matched the shortest distance between loci within each contact. Establishing which subsets of backbone loci preferentially occur together will therefore require accounting for both genomic distance and incomplete sampling in individual cells.

The distinction between missing observations and genuine variation among cells is particularly important for scPore-C. Methods such as Higashi use similarities among cells to impute sparse single-cell Hi-C maps [43]. For scPore-C, the additional challenge is to infer which loci may have occurred together on one molecule. We plan to extend our preliminary augmentation approach by combining the population backbone with each cell’s observed contacts to estimate probabilities for both intra- and inter-chromosomal contacts of varying orders. A key test in independent cells will be whether augmentation improves the recovery of complete contacts while preserving differences in contact partners among cells.

The mathematical roles of nonlinear singular vector centrality and Forman–Ricci curvature (FRC) in backbone selection warrant further study. The two measures ranked inter-chromosomal loci similarly, yet selected different sets of contacts. For future work, we can examine when the magnitude of FRC provides information beyond centrality by varying how smaller contacts are nested within larger ones while preserving locus degrees and contact orders. We will also assess how sensitive each score is to the distinct Pore-C filters used such as mapping quality and locus coverage.

Finally, differences in higher-order chromatin organization across cell lines may be difficult to detect in pairwise maps. At the human *β*-globin locus, Zhong *et al*. [44] identified a cell type-specific enhancer hub in K562 cells despite similar local pairwise contact maps in K562 and GM12878 cells. For future work, we may compare backbones across cell lines of the same species at matched sequencing depths and genomic resolutions. Of particular interest are loci that remain structurally prominent across cell lines but associate with different partners. Comparing the transcriptional activity of these partners may help explain how changes in higher-order chromatin organization relate to cell type-specific gene expression.

## 4 Materials And Methods

### 4.1 Cell Culture

F121-9 mESCs were cultured in serum-free ES medium (SFES) with 2i supplements and LIF (Cell Guidance Systems GFM200) according to the 4DN standard protocol. Briefly, cells were grown on gelatin-coated plates and passaged every 2 days using accutase (EMD Millipore SF006). Cells were detached from the plate using accutase, neutralized with SFES, and replated at a 1:6–1:10 ratio. Reagents included SFES base media and Pi media, both prepared according to standard recipes. Additionally, 7.5% BSA in PBS was prepared by dissolving 1.875 g BSA in 25 mL PBS, followed by sterile filtration. PD, CHIR, and LIF were reconstituted and aliquoted as per manufacturer instructions. Reagents and culture media were prepared fresh.

### 4.2 Population Pore-C Protocol

We performed population Pore-C as previously described [8, 10].

#### Cross-Linking

5.75 million cells were washed three times in chilled 1X phosphate buffered saline (PBS) in a 50 ml centrifuge tube, pelleted by centrifugation at 500 g for 5 min at 4°C between each wash. Cells were resuspended in 10 ml room temperature 1X PBS 1% formaldehyde (Fisher Scientific Cat no. BP531-500) by gentle pipetting with a wide-bore tip and incubated at room temperature for 10 min. To quench the cross-linking reaction, 527 *µ*l of 2.5 M glycine was added to achieve a final concentration of 125 mM in approximately 10.5 ml. Cells were incubated for 5 min at room temperature followed by 10 min on ice. The cross-linked cells were pelleted by centrifugation at 500 g for 5 min at 4°C.

#### Restriction Enzyme Digest

The cell pellet was resuspended in 500 *µ*l of cold permeabilization buffer (10 mM Tris-HCl pH 8.0, 10 mM NaCl, 0.2% IGEPAL CA-630, 100 *µ*l of protease inhibitor cocktail, Roche Cat no. 11836170001) and placed on ice for 15 min. One tablet of protease inhibitor cocktail was dissolved in 1 mL nuclease-free water, and 100 *µ*l from that was added to a 500 *µ*l permeabilization buffer. Cells were centrifuged at 500 g for 10 min at 4°C, after which the supernatant was aspirated and replaced with 200 *µ*l of chilled 1.5X New England Biolabs (NEB) Cutsmart buffer. Cells were centrifuged again at 500 g for 10 min at 4°C, then aspirated and resuspended in 300 *µ*l of chilled 1.5X NEB Cutsmart buffer. To denature the chromatin, 33.5 *µ*l of 1% w/v sodium dodecyl sulfate (SDS, Invitrogen Cat no. 15553-035) was added to the cell suspension and incubated for exactly 10 min at 65°C with gentle agitation, then placed on ice immediately afterward. To quench the SDS, 37.5 *µ*l of 10% v/v Triton X-100 (Sigma Aldrich Cat no. T8787-250) was added for a final concentration of 1%, followed by incubation for 10 min on ice. Permeabilized cells were then digested with a final concentration of 1 U/*µ*l of NlaIII (NEB-R0125L) and brought to volume with nuclease-free water to achieve a final 1X digestion reaction buffer in 450 *µ*l. Cells were then mixed by gentle inversion. Cell suspensions were incubated in a thermomixer at 37°C for 18 hours with periodic rotation.

#### Proximity Ligation

NlaIII restriction digestion was heat-inactivated at 65°C for 20 min. For proximity ligation, we added 100 *µ*l of 10X T4 DNA ligase buffer (NEB), 10 *µ*l of 10 mg/mL BSA, and 50 *µ*l of T4 Ligase (NEB M0202L) in a total volume of 1000 *µ*l with nuclease-free water. The ligation was cooled to 16°C and incubated for 6 hours with gentle rotation.

#### Reverse Cross-Linking And DNA Purification

To reverse cross-links, the proximity-ligated sample was treated with 100 *µ*l Proteinase K (NEB P8107S-800U/mL), 100 *µ*l 10% SDS (Invitrogen Cat no. 15553-035), and 500 *µ*l 20% v/v Tween-20 (Sigma Aldrich Cat no. P1379) in a total volume of 2000 *µ*l with nuclease-free water. The mixture was incubated in a thermal block at 56°C for 18 hours. To purify DNA, the sample was transferred to a 15 ml centrifuge tube, rinsing the original tube with a further 200 *µ*l of nuclease-free water to collect any residual sample, bringing the total sample volume to 2.2 ml. DNA was then purified from the sample using a standard phenol-chloroform extraction and ethanol precipitation.

#### Nanopore Sequencing

Purified DNA was Solid Phase Reversible Immobilization (SPRI) size-selected before library preparation with a bead ratio of 0.48X for fragments *>* 1.5 kb. The *>* 1.5 kb products were prepared for sequencing using the protocol provided by Oxford Nanopore Technologies. In brief, 1 *µ*g of genomic DNA input was used to generate a sequencing library according to the protocol provided for the SQK-LSK109 kit (Oxford Nanopore Technologies, Oxford Science Park, UK, version GDE_9063_v109_revU_14Aug2019). After the DNA repair, end prep, and adapter ligation steps, SPRI select bead suspension (Cat No. B23318, Beckman Coulter Life Sciences, Indianapolis, IN, USA) was used to remove short fragments and free adapters. A bead ratio of 1X was used for DNA repair and end prep, while a bead ratio of 0.4X was used for the adapter ligation step. Qubit dsDNA assay (ThermoFisher Scientific, Waltham, MA, USA) was used to quantify DNA, and ∼300 ng to 400 ng of DNA library was loaded onto a P2 flow cell. For mESCs, 4 sequencing runs were conducted.

### 4.3 Single-Cell Pore-C Protocol

We adapted the single-cell Hi-C procedure [28, 29] for long-read sequencing. We used NlaIII as in population Pore-C [8, 44]. Biotin fill-in was omitted because NlaIII generates 3^′^ overhangs. We used barcode adapters from the Oxford Nanopore Technologies (ONT) PBC-096 PCR barcoding kit.

#### Cell Fixation, Permeabilization, Digestion And Ligation

Cells were fixed with 2% paraformaldehyde (PFA) for 10 minutes at room temperature [44]. Following fixation, cells were permeabilized and the chromatin digested with NlaIII at 37°C overnight, using 1,250 units per 500 *µ*l reaction (2.5 units/*µ*l). NlaIII was then heat-inactivated for 20 minutes at 62°C. In-nucleus proximity ligation was performed at 16°C overnight. In-nucleus end prep/FFPE/dA tailing was performed with modifications from the ONT LSK109 gDNA WGA protocol and Nagano et al. [29, 44]. Each sample reaction contained 48 *µ*l of DNA, 3.5 *µ*l of NEBNext FFPE DNA Repair Buffer, 3.5 *µ*l of Ultra II End-prep reaction buffer, 3 *µ*l of Ultra II End-prep enzyme mix, and 2 *µ*l of NEBNext FFPE DNA Repair Mix for a total volume of 60 *µ*l.

#### ONT Barcode Ligation

ONT barcode adapter (BCA) ligation was performed with modifications from the ONT gDNA LSK114 PBC096 protocol and adapted for in-nucleus ligation based on other scHi-C methods using bridge adapters. Each ligation reaction contained 15 *µ*l of end-prepped DNA, 10 *µ*l of ONT BCA adapter, and 25 *µ*l of Blunt/TA Ligase Master Mix for a total volume of 50 *µ*l. The reaction was incubated overnight at 16°C.

#### Isolation Of Single Cells

FACS sorting of Hoechst-stained nuclei was performed into 96- or 384-well plates, with one nucleus per

#### Reverse Cross-Linking, Amplification And Size Selection

Crosslinks were reversed in 2 *µ*l PBS at 65°C (75°C lid) for 16 hours, followed by holding at 4°C. PCR amplification was performed using NEB LongAmp Hot Start Taq polymerase. Each 10 *µ*l PCR reaction contained 2 *µ*l of the reversed cross-linked nuclei in PBS, 2.6 *µ*l of nuclease-free water, 5 *µ*l of 2x LongAmp Taq Master Mix, and 0.4 *µ*l of 10 *µ*M ONT barcode primer (final concentration 0.4 *µ*M). PCR consisted of initial denaturation at 95°C for 3 minutes (105°C lid), 25–35 cycles of 95°C for 15 seconds, 62°C for 15 seconds, and 65°C for 30 minutes, final extension at 65°C for 10 minutes and a hold at 4°C. Pooled PCR products from 96 barcoded nuclei were treated with exonuclease and purified and size-selected using a 0.5X SPRIselect bead cleanup (typically 331.5 *µ*l of SPRI beads per 663 *µ*l PCR pool + Exo I). End repair and dA-tailing were performed with modifications from the ONT PCR barcoding protocol. Each 60 *µ*l reaction contained 50 *µ*l of purified PCR product, 7 *µ*l of Ultra II End-prep reaction buffer, and 3 *µ*l of Ultra II End-prep enzyme mix. Following AMX adapter ligation and purification with 1X SPRI beads, we used a Sage Science PippinHT device with the ‘range+T’ protocol to collect fragments *>* 1.5 kb.

#### Single-Cell Nanopore Sequencing

Purified concatemers from four samples, each containing 96 single cells (ONT barcodes from EXP-PBC096), were prepared for sequencing using the ONT SQK-LSK114 kit. Approximately 13–20 fmol of each prepared library was loaded onto an ONT P2 flow cell. Raw signals were basecalled using Dorado with the high-accuracy model dna_r10.4.1_e8.2_400bps_hac@v4.2.0 and demultiplexed using `guppy.` Reads with a quality score less than 9 were discarded.

### 4.4 Pore-C Pipeline

#### Read Alignment And Contact Identification

We processed the reads using a `Snakemake` workflow [18] based on the Pore-C pipeline [8, 11]. Reads were digested *in silico* at NlaIII sites using `pore-c-py digest.` Monomers were aligned to the mouse genome (mm39) using `minimap2` with parameters `-ax map-ont -k 15 -w 5` [21]. Alignments were assigned to reference restriction fragments. We applied the proximity, adjacency and isolation filters in `pore-c-py` and grouped the remaining fragments by their original read identifiers.

#### Incidence Matrices

At a given resolution, we assigned the fragments on read *j* to genomic bins and retained the set *E*_*j*_ of distinct bins. We constructed the incidence matrix *B* of the hypergraph ℋ= (*V, ℰ*), where *V* is the set of loci and *ℰ*= (*E*_1_, …, *E*_*m*_) is the collection of read contacts. We set *B*_*ij*_ = 1 if locus *i* ∈ *E*_*j*_ and *B*_*ij*_ = 0 otherwise. The column sum gives the contact order and the row sum gives the locus degree. We stored sparse incidence matrices with locus and read annotations. Two reads with the same support have identical columns and distinct read identifiers. The multiplicity of a support is the number of reads with that support.

#### Population Filtering

We calculated locus degrees before filtering. Let *Q*_1_ and *Q*_3_ be the first and third quartiles of the degrees and let IQR = *Q*_3_ −*Q*_1_. We retained bins with degrees between *Q*_1_− 1.5 IQR and *Q*_3_ + 1.5 IQR, inclusive. The genome-wide limits were 2,419.25 and 4,393.25. Owing to lower coverage of chromosome X, we calculated its lower limit from the chromosome X quartiles (1,205.625) and retained the common upper limit. This retained 164 of 167 chromosome X bins, compared with eight under the genome-wide lower limit. After removing excluded loci, we retained reads with median mapping quality of at least 30 and two through ten distinct remaining bins. We recalculated contact order, chromosome membership and locus degree. Population reads were not deduplicated.

#### Single-Cell Filtering

Only scPore-C underwent similarity-based duplicate filtering. Within a cell, we compared sets of mapped monomers using `MinHash` signatures with 128 permutations and locality-sensitive hashing at a Jaccard similarity threshold of 0.5 [20]. Within candidate groups we retained the read with the highest mean mapping quality and reads identified as unique by the monomer comparison. We applied the previously computed duplicate flags by matching read identifiers to the single-cell data. We aligned single-cell loci to the 2,491 population bins by chromosome and bin start and restricted the trimmed supports to orders 2–10, without an additional mapping-quality cutoff. Of 26,468,288 order-eligible reads, 10,208,218 were flagged, leaving 16,260,070. Where distinct supports were required, we grouped identical supports within each cell after filtering and recorded their multiplicities separately.

### 4.5 Comparison Of Pore-C And Hi-C

#### Hi-C Reference Maps

We used three genome-wide mESC Hi-C maps at 1 Mb resolution. Our primary reference was parental i8, an F121-9 derivative [7]. We summed counts across both replicates and the 129 and CAST homologs. Both samples preceded recombination at the engineered sites on chromosome 9, so we retained this chromosome. For the intra-chromosomal backbone comparisons we also used F121-6 bulk Hi-C [13] and pooled the native 1-Mb Hi-C maps of 3,882 diploid F1 2-1 cells [28, 38]. We included F121-6 promoter-capture Hi-C [34] only in Supplementary Figure S1 because it targets a subset of loci.

#### Map Alignment And Reference Comparisons

We matched bins separately for each pair of maps across chromosomes 1–19 and X. Across genome assemblies, we used UCSC alignment chains [16] and accepted partial overlaps when each bin was the other’s unique best match on the same chromosome. We matched 2,490 of 2,491 filtered mm39 bins to the mm10 i8 map and 2,569 bins before filtering.

For each pair of Hi-C references, we calculated Pearson *r* on genome-wide off-diagonal counts before normalization. To compare contacts at the same genomic separation, we calculated the HiCRep stratum-adjusted correlation coefficient (SCC) [41] over 1–5 Mb and reported the median across 19 autosomes (Supplementary Section A.8).

#### Pairwise Contact Maps

For a read of order *k*, clique expansion adds one count to each of its 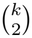 unordered locus pairs. We excluded the main diagonal from bias estimation and correlations. Genome-wide matrices were balanced separately by ICE [15] for at most 1,000 iterations with a bias variance tolerance of 10^−10^. For chromosome-specific balancing we used the Knight–Ruiz algorithm [17] with at most 5,000 iterations and tolerance 10^−6^. Pearson correlations used each jointly finite off-diagonal pair once, including shared zeros. For the genome-wide filtered comparison this gave 3,098,805 pairs. The logarithmic display transformation and color limits were applied only for visualization. The displayed Pore-C diagonal was twice the locus degree.

#### Compartment Scores

We divided balanced contact values by the mean of the corresponding matrix diagonal, including zeros, to obtain observed/expected (O/E) values. Undefined ratios were set to zero. For the population comparison, diagonals followed the retained matrix indices. We excluded the main diagonal and unusable bins and obtained compartment scores from the leading eigenvector of the correlation matrix of O/E profiles [23]. We aligned the signs of the Pore-C scores to the Hi-C scores and used unsmoothed scores for correlation.

### 4.6 Inter- And Intra-Chromosomal Hypergraphs

For chromosome *r*, let *V*_*r*_ be its set of retained loci. The inter-chromosomal hypergraph contained the complete support *E*_*j*_ of every read meeting at least two chromosomes. For the intra-chromosomal (cis) hypergraph of chromosome *r*, we used

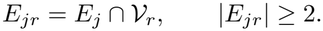

We kept the parent read identifier, its complete support and whether the parent was confined to chromosome *r* (intact) or spanned chromosomes (mixed). A read could contribute at most one projection per chromosome.

Hyperedges had unit weight in both constructions. All read copies contributed to the calculations, including those whose supports became identical after projection.

### 4.7 Nonlinear Singular Vector Centrality

We used the nonlinear singular vector centrality model of Tudisco and Higham [36]. Let **x** and **y** denote the locus and hyperedge scores, each normalized to sum to one. Given the incidence matrix *B* of the hypergraph under consideration, the scores satisfy

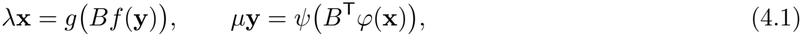

where the four functions act componentwise. For the inter-chromosomal backbone, we used Max NSVC with *f* (*t*) = *g*(*t*) = *t, φ*(*t*) = *t*^10^ and *ψ*(*t*) = *t*^1*/*10^. Thus, a contact’s score emphasizes its most central loci. For each chromosome-specific backbone we used Power NSVC with *f* (*t*) = *t*^1.56^, *g*(*t*) = *t*^1*/*2^, *φ*(*t*) = *t*^2.02^ and *ψ*(*t*) = *t*^1*/*2^. The same exponents were used for all chromosomes and cell lines. Supplementary Section A.2 gives the iterations and alternative functions.

### 4.8 Forman–Ricci Curvature

We used a partially ordered set (poset) to represent inclusion relationships among the loci and contacts [12,40]. Each locus and each read hyperedge was represented by a vertex. We joined two vertices when one support was a strict subset of the other with no intermediate support. For each successive pair of such relations *p*≺ *q* ≺*r*, we added the closing edge {*p, r*} and filled the triangle {*p, q, r*}. Equal supports on distinct reads were incomparable. All weights were one.

Let *d*_Δ_(*p*) be the number of edges incident to *p* in this complex and *T* (*e*) the number of filled triangles incident to edge *e*. For *e* = {*p, q*}, we calculated

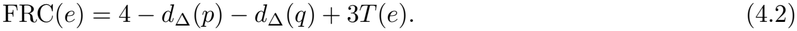

For each non-isolated vertex we used the degree-normalized curvature

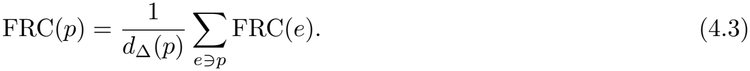

We assigned this score to the corresponding locus or hyperedge. We took the absolute value after averaging the signed edge curvatures.

### 4.9 Backbone Selection

We selected a contact *j* when *y*_*j*_ *> τ*_*y*_ and |FRC(*j*) | *> τ*_*F*_ . In the inter-chromosomal hypergraph, we applied an adapted knee procedure to the two score distributions separately [35] (Supplementary Section A.4). We separately identified high-scoring loci by the intersection of the two 90th-percentile locus thresholds. Locus membership was not a condition for selecting reads.

For the cis backbone, *τ*_*y*_ and *τ*_*F*_ were the respective 85th percentiles over all eligible read projections on the chromosome, pooling orders. Ties at either threshold were excluded. We varied both percentiles together to assess the sensitivity of the number selected. In combining the two backbones, we retained the identities of the parent reads and their selected projections. We counted a shared read identifier only once when reporting the number of original reads.

### 4.10 Biological Enrichment Of Inter-Chromosomal Contacts

We calculated Spearman correlations over loci with finite values for both features. For an annotation *f* and contact *E*, we used the maximum finite member value *s*_*f*_ (*E*) = max_*v*∈*E*_ *f* (*v*), retaining zeros. We randomly ordered backbone reads and sampled non-backbone controls without replacement, requiring identical order and the same set of participating chromosomes (MATLAB random seed 1). We excluded reads without a match. The same 37,845 pairs were used for each track. We reported the ratio of the two mean scores and the median of the within-pair differences. We used two-sided Wilcoxon signed-rank tests and adjusted across 12 tracks by the Benjamini–Hochberg procedure [4]. Since reads can share loci, these comparisons describe associations at the contact level. The gene counts for individual reads came from the read annotations, separately from the gene counts assigned to 1-Mb loci.

### 4.11 Comparisons Of Chromosome-Specific Backbones

#### Genomic Span And Repeated Contacts

We defined span as the difference between the outermost bin starts in genomic coordinates. Given *N* read projections with *U* distinct supports, the fraction of repeated observations was (*N* − *U* )*/N* . To compare individual scores with the joint selection, we ranked all projections by either score and retained as many as in the joint backbone within each chromosome, projected order and parent class. We repeated the comparison with exact span in megabases as an additional matching variable. We resolved boundary ties by random sampling and reported chromosome medians over 100 draws.

#### Compartment Composition

We calculated compartment scores separately for each Hi-C reference on its native 1-Mb grid, using at least four common entries for each profile correlation. We oriented the eigenvector to correlate positively with gene count. We classified a projection with complete assignments as A-only, B-only or mixed A/B according to the signs of the scores. For each selected projection we averaged nonselected projections in the same matching group. Groups accounted for chromosome, order, 5-Mb span interval, intact or mixed parent, origin of the support, support multiplicity and locus coverage (Supplementary Section A.5). We averaged over selected projections with controls.

#### Agreement With Hi-C

For each NSVC function we recomputed both the selection and its controls. We sampled equal numbers of selected and nonselected read projections without replacement within chromosome, order, 5-Mb span interval and parent class, using the size of the smaller group. We used the ICE corrections estimated from the full population Pore-C map for both samples, and balanced each Hi-C reference separately. We computed Pearson correlations over all matched off-diagonal cis pairs, including zeros at all separations. For each chromosome we summarized correlations and within-draw differences by their medians over 40 draws. We then took medians across the 20 chromosomes, giving each chromosome equal weight.

### 4.12 Intra-chromosomal Backbones In F15 And GM12878 Cells

#### Discovery And Test Data

We used scNanoHi-C data from Li *et al*. [22] (GEO `GSE217189`). For F15 we pooled the 96 cells in library 1 (`GSM7182112`) for backbone extraction and reserved the 192 cells in libraries 2 and 3 (`GSM7182113` and `GSM7182114`) for comparison. For GM12878, we pooled 21 bulk Pore-C runs from Deshpande *et al*. [8] (`GSM4490689`) and used the 24 high-depth scNanoHi-C cells (`GSM6706395`) for comparison.

We reconstructed scNanoHi-C molecules by full read identifier within each cell, counting each alignment identifier once across passing pairs. For bulk Pore-C we used the deposited passing alignments. We required median alignment mapping quality of at least 30 and assigned alignment midpoints to 1-Mb bins on the autosomes and chromosome X (mm10 for F15 and GRCh38 for GM12878). We retained all occupied bins, without applying the F121-9 locus-degree filter. We retained whole reads of order 2–10 and projected them onto chromosomes as in Methods 4.6. Only the discovery data entered the centrality, curvature and threshold calculations.

#### Matched Controls

For each distinct cis support *E* we calculated its multiplicity *m*_*E*_ in the discovery data and the mean of log(1 + *d*_*i*_ −*m*_*E*_) over its loci, where *d*_*i*_ counts incident projections on that chromosome. This removes the support’s own contribution to coverage. We matched on chromosome, order, exact multiplicity, span interval ⌊2 log_2_(*s*)⌋ for span *s* in megabases, and coverage quintile within chromosome and order. We excluded groups lacking a selected or a nonselected support. In a second comparison, we also matched the minimum distance between consecutive bins of the support.

#### Single-Cell Comparisons

For supports of order at least three, exact recurrence required an identical chromosome projection on one test molecule. We counted test cells containing each support and calculated the fractions observed in at least one and at least two cells. To assess pair coverage, let *P*_*c*_ be the union of locus pairs on all observed reads in cell *c*. For each support *E* we calculated

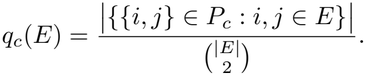

Each selected support had weight one. In a matched group containing *b* selected supports and *u* controls, each control had weight *b/u*. We used the resulting weighted means for exact recurrence and for pair coverage in each cell. This gives equal weight to each selected support regardless of its order.

#### Contact Map Comparisons

We included all matched orders 2–10. In each group, we sampled min(*b, u*) distinct supports from each side without replacement and retained all their observed copies. We compared each resulting clique-expanded map with the same pooled test map. We computed Pearson *r* on raw counts in the entire strict upper triangle of the physical 1-Mb cis grid, including shared zeros. We also computed the HiCRep stratum-adjusted correlation coefficient (SCC) [41] for genomic separations of 1–5 and 1–20 Mb (Supplementary Section A.8). We took the median over 30 draws per chromosome and then the median over chromosomes. The draws reused the same test cells.

### 4.13 Single-Cell Pore-C Profiles

A read was intra-chromosomal if all retained loci were on the same chromosome and inter-chromosomal otherwise. A read of order *k* with *k*_*r*_ loci on chromosome *r* contributed 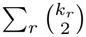 cis pairs and 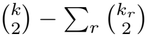 trans pairs. We divided the sums of these counts within each cell to obtain its cis/trans pair ratio. For pooled comparisons, we summed inter-chromosomal locus-pair counts by chromosome pair and calculated Pearson *r* on log_10_(1 + *C*) over the 190 pairs of chromosomes. For exact overlap we compared complete distinct supports before chromosome projection. We used subsampling of distinct inter-chromosomal supports to compare variation within and between cells (Supplementary Section C.4).

### 4.14 Backbone-Guided Augmentation Of scPore-C

We used 34 cells from batch o4 with at least 10,000 filtered reads before projection. The candidate set consisted of the 11,699 distinct cis supports in the F121-9 population backbone. We excluded a candidate if an observed read in that cell contained all its loci or if fewer than half of its loci had been detected in the cell. For each remaining candidate *E*, we averaged its population centrality and absolute FRC percentile ranks within chromosome and order to obtain a population score *P* (*E*).

An attention-based model trained on observed scPore-C contacts estimated how well the other loci in *E* and the observed contacts of cell *c* predicted each member in turn. We ranked the mean log conditional probability of the members within a shortlist of up to 500 candidates per cell and order, giving a cell score *C*_*c*_(*E*) (Supplementary Section D). We selected up to 100 candidates per cell and order across chromosomes by decreasing [*P* (*E*) + *C*_*c*_(*E*)]*/*2. We used the fitted model without further training and never supplied the proposals as observations. Each observed or proposed cis support counted once within a cell. The fraction proposed was the number of distinct proposals divided by the combined number of observed and proposed supports.

### 4.15 Public Data Sources

#### Hi-C

The parental i8 replicates are available under `GSE293678` (`GSM8888289` and `GSM8888290`) [7], F121-6 bulk Hi-C under `GSM1868575` [13], and F1 2-1 single-cell Hi-C under `GSE94489` [28, 38, 39]. We obtained F121-6 promoter-capture Hi-C from 4D Nucleome (`4DNES7BN9OCB`, file `4DNFICF9PA9C`) [34].

#### Genomic Annotations

We used processed F121-9 data from the 4D Nucleome Data Portal. The ATAC-seq files were `4DNFI3ARZKH6`, `4DNFIPVAKPXA` and `4DNFIXT1TVT4.` The CTCF, H3K27ac and H3K27me3 files were `4DNFIFFXFV82`, `4DNFIXE23VC7` and `4DNFI7UN2C36`, respectively. The RNA-seq source files were `4DNFI12AUKQS`, `4DNFI4XVSIFH`, `4DNFIFVPB94O`, `4DNFIUW8CG2I`, `4DNFIW5IZKYG` and `4DNFIXOTRTRM.` Of the six RNA-seq tracks in the source data, tracks 1–5 were included in the matched inter-chromosomal comparison. Pol II signal was obtained from the TIP-seq study of Bartlett *et al*. [2] (`GSE188512`). We used signals aggregated to 1-Mb loci.

### 4.16 Data Availability

Raw data generated in this study will be made publicly available upon publication. Raw and processed data are available upon request.

### 4.17 Code Availability

The source code used for this study is being organized for public release.

## Acknowledgments

This work was supported by the Air Force Office of Scientific Research (AFOSR) under Award No. FA9550-22-1-0215 to I.R. and A.B.; the Defense University Research Instrumentation Program (DURIP) under Awards No. FA9550-19-1-0123 (2019) and FA9550-22-1-0116 (2022); the Smale Institute; and the Forbes Institute for Cancer Discovery. A.M.B. was partially supported by NSF grants DMS-2103026 and DMS-2605290, and AFOSR grants FA 9550-22-1-0215 and FA 9550-23-1-0400. E.S. was partially supported by the Grant FA9550-22-1-0215 (AFOSR). J.C. was partially supported by the National Institute of General Medical Sciences (NIGMS) under Award No. GM150581. Oxford Nanopore provides the instruments and reagents for generating single-cell Pore-C data.

## Appendix A Hypergraph Measures And Backbone Selection

### A.1 Contacts, Supports And Chromosome Projections

Let *V* be the set of genomic loci and *ℰ*= (*E*_1_, …, *E*_*m*_) the family of observed contacts. We use the read index *j* to distinguish two observations even when their supports, i.e., the sets of loci on the two reads, are identical. The incidence matrix *B* has one row per locus and one column per observation, with *B*_*ij*_ = **1** {*i* ∈ *E*_*j*_}. The row sum *d*_*i*_ is the number of contacts containing locus *i* and the column sum *k*_*j*_ is the order of contact *j*.

The inter-chromosomal hypergraph contains each read spanning more than one chromosome in its entirety. For a chromosome *r* with locus set *V*_*r*_, we formed a separate hypergraph from the indexed family

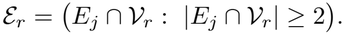

For example, a read {*A*_1_, *A*_2_, *A*_3_, *B*_1_, *B*_2_, *C*_1_} enters the inter-chromosomal calculation as a sixth-order contact. It supplies a triple on chromosome *A*, a pair on *B* and no contact on *C*. An independent read {*A*_1_, *A*_2_, *A*_3_} would give a second copy of the same triple on *A*. Retaining the parent identifier allows us to count the copies separately during backbone selection and to identify their origin afterwards.

### A.2 Nonlinear Singular Vector Centrality

In Eq. (4.1), *f* and *g* determine how the incident hyperedges contribute to each locus, while *φ* and *ψ* determine how the member loci contribute to each hyperedge [36]. We used the following functions.

| Model | *f*(*t*) | *g*(*t*) | *φ*(*t*) | *ψ*(*t*) |
|---|---|---|---|---|
| Linear | *t* | *t* | *t* | *t* |
| Log–exp | *t* | *t*<sup>1/10</sup> | log *t* | exp *t* |
| Power | *t*<sup>*a*</sup> | *t*<sup>*b*</sup> | *t*<sup>*c*</sup> | *t*<sup>*d*</sup> |
| Max | *t* | *t* | *t*<sup>10</sup> | *t*<sup>1/10</sup> |

With Linear NSVC, substitution of the hyperedge equation into the locus equation gives *BB*^T^*x* = *λµx*. Thus the two vectors are the left and right singular vectors of *B* corresponding to the leading singular value for a connected incidence graph. With Log–exp NSVC, 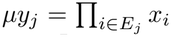. Since the positive scores sum to one, adding a member to a given set decreases this product. This dependence on order helps explain the predominance of low-order contacts under this rule.

For Max NSVC, write 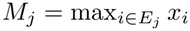. Since at least one member attains the maximum,

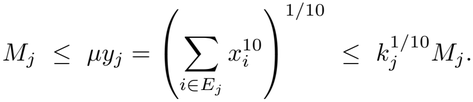

The Max function therefore approximates the largest member score, with the remaining members still contributing to the sum.

#### Power Functions

For the Power model the two equations are

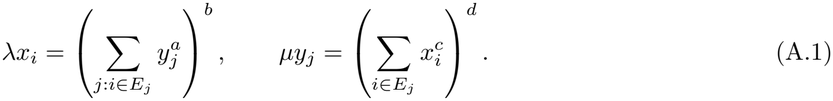

Increasing *a* emphasizes the more central contacts incident to a locus. Increasing *c* emphasizes the more central loci on a contact. To see how the exponents interact, set *u* = *x*^1*/b*^ and *v* = *y*^1*/d*^, with powers taken componentwise. Then *u* ∝ *Bv*^*ad*^ and *v* ∝ *B*^T^*u*^*bc*^. For positive exponents the transformations preserve ranks. In the cis analysis we fixed (*a, b, c, d*) = (1.56, 0.5, 2.02, 0.5) for all chromosomes, giving *ad* = 0.78 and *bc* = 1.01.

#### Existence And Uniqueness

We recall the result of Tudisco and Higham for the homogeneous models [36]. A function *h* of degree *α* satisfies *h*(*tz*) = *t*^*α*^*h*(*z*) for positive *t*. We restrict the calculation to loci incident to at least one contact.

**Theorem A.1** (Tudisco And Higham, Theorem 2.2). *Suppose f, g, φ, ψ preserve order and have homogeneity degrees α, β, γ, δ, respectively. Put ρ* = |*αβγδ*| . *The positive locus and hyperedge vectors solving Eq*. (4.1) *are unique upon normalization if ρ <* 1. *For ρ* = 1 *the same conclusion holds when the maps are positive and differentiable on positive arguments and the bipartite graph of loci and incident hyperedges is connected*.

For the Power exponents above, *ρ* = 0.7878. Both Linear and Max have *ρ* = 1, so the connectivity condition matters for these models. The Log–exp model falls outside this homogeneity argument.

#### Numerical Iteration

Write *N* (*z*) = *z/*∥*z* ∥_1_. For the inter-chromosomal computation, we initialized *x* and *y* with positive entries and updated the vectors simultaneously using the nonlinear power iteration [36],

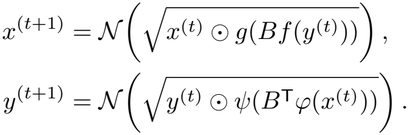

We stopped when the sum of the Euclidean norms of the two changes was below 10^−6^. For the chromosome-specific F121-9 calculations, we initialized *x* uniformly on incident loci and alternated

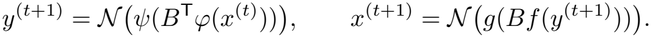

The stopping condition was ∥*x*^(*t*+1)^ − *x*^(*t*)^ ∥_1_ *<* 2×10^−13^. Power NSVC required 37–53 iterations across the 20 chromosomes. Identical columns receive identical hyperedge scores, and each column contributes separately to the next locus update.

### A.3 Forman–Ricci Curvature Of Nested Contacts

#### From A Hypergraph To A Partially Ordered Set

We represented each locus and each observed contact by a vertex *p* with associated support *S*(*p*). For a locus, *S*(*p*) is its singleton set. We defined *p < q* if *S*(*p*) ⊊ *S*(*q*). Together with equality of vertices this defines a partial order. In particular, two different observations of the same set are incomparable. We used the inclusion relations in this partially ordered set to construct the complex for Forman–Ricci curvature [12, 40].

#### Covering Relations And Triangles

We say that *q* covers *p*, written *p* ≺ *q*, if *p < q* and no vertex *u* satisfies *p < u < q*. The Hasse diagram contains one edge for each covering relation. Covers can join contacts differing by more than one locus if the intermediate supports were never observed. For every chain *p*≺ *q* ≺*r*, we added an edge { *p, r*} and a filled triangle { *p, q, r*} . Distinct intermediate vertices give distinct triangles, but the closing edge for fixed endpoints is counted only once. A triangle records two successive inclusions. Its construction requires no additional three-way contact.

#### Example With Four Loci

Take *S*(*p*_*i*_) = {*v*_*i*_} for *i* = 1, …, 4 and three contacts

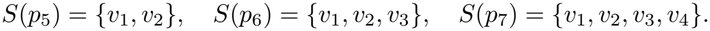

The six covering edges, abbreviated by their endpoints, are 15, 25, 36, 47, 56, 67. For example, *p*_1_ *< p*_6_ is mediated by *p*_5_, whereas *p*_3_ ≺*p*_6_. The chains 156, 256, 367, 567 add edges 16, 26, 37, 57 and four triangles. The resulting complex contains seven vertices and ten edges.

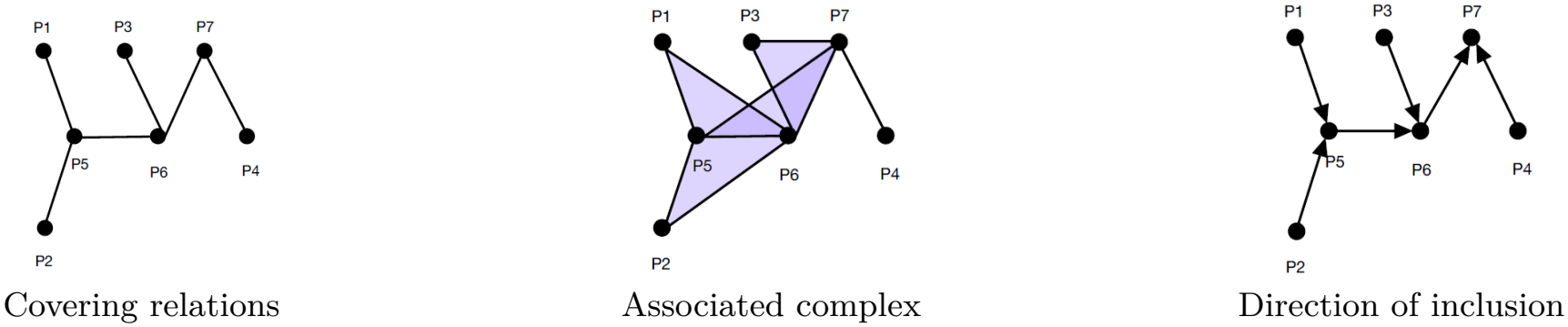

The degrees in vertex order are (2, 2, 2, 1, 4, 5, 4). Edge 56 belongs to three triangles with third vertices *p*_1_, *p*_2_, *p*_7_. By Eq. (4.2), FRC(56) = 4 − 4 − 5 + 3(3) = 4. The edges incident to *p*_5_ are 15, 25, 56, 57, with signed curvatures 1, 1, 4, −1. Applying Eq. (4.3) gives

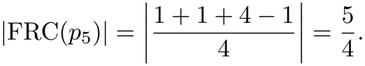

Taking the absolute value after averaging allows curvatures of opposite sign to offset one another.

#### Repeated Observations Of The Same Support

Suppose we observe a second copy *p*_8_ of *p*_5_. The new vertex has the same neighbors as *p*_5_, with no edge between the copies. The degrees of *p*_1_, *p*_2_, *p*_6_, *p*_7_ each increase by one. For either copy the incident curvatures are now 0, 0, 3, −2, giving an absolute mean of 1*/*4. Thus a repeated observation can change the curvature of a support even though its member loci remain unchanged.

For computation, the strict inclusion relations can be found once for each distinct support. For each copy of a vertex, an adjacent support of multiplicity *m* supplies *m* neighbors. For fixed endpoints, an intermediate support of multiplicity *m* supplies *m* distinct triangles. Keeping track of these counts reproduces the degrees and triangle counts of the complex with one vertex per read. Each edge and triangle in that complex has unit weight.

### A.4 Thresholds For Inter- And Intra-Chromosomal Contacts

#### Inter-Chromosomal Contacts

We applied a chord-distance criterion adapted from the knee method [35] to Max NSVC and |FRC| separately. Let *s*_1_ *>* · · ·*> s*_*K*_ be the distinct scores among *m* observations and let *n*_*i*_ be the number of observations with score *s*_*i*_. Distinct scores specify points on the curve, while their frequencies determine how many reads pass each cutoff.

##### Algorithm 1

Selection Of An Inter-Chromosomal Score Threshold

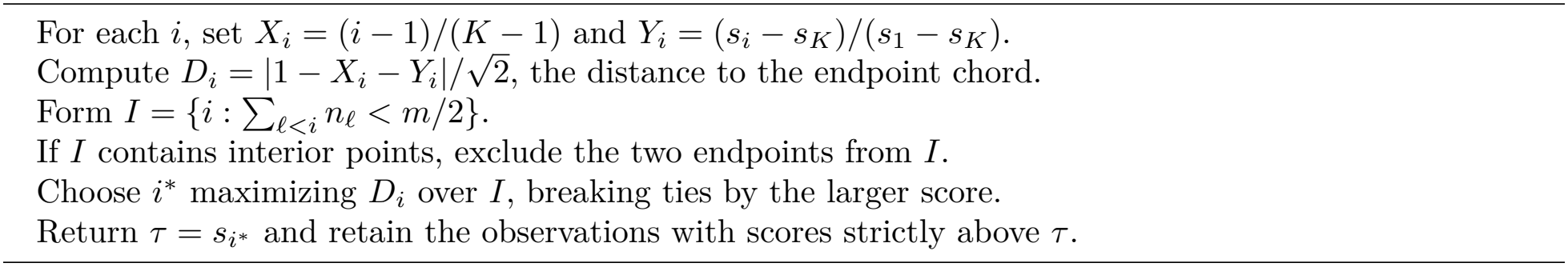

The cutoffs were approximately 8.1238891 × 10^−7^ for centrality and 2, 178.9 for absolute curvature. Of 1,483,926 inter-chromosomal reads, 125,616 exceeded the centrality cutoff and 436,907 exceeded the curvature cutoff. Their intersection comprised 39,165 reads with 38,998 distinct supports.

We separately applied the 90th percentile of each locus score, approximately 4.8486 × 10^−4^ and 2, 687.36, respectively. The intersection contained 220 of 2,491 loci. All but one selected read contained at least one of these loci, and 43.27% contained two or more. Among the remaining inter-chromosomal reads, 68.92% contained none (Supplementary Figure S4b,e). We did not require a read to contain one of these loci when selecting the backbone. The designation *essential* in Figure 2 refers to this structural ranking of loci.

#### Chromosome-Specific Contacts

For each chromosome *r* we calculated the 85th percentile of both scores over all of its projections, including repeated observations. For *m*_*r*_ scores sorted in ascending order, score *i* was assigned position (*i* −1*/*2)*/m*_*r*_. We interpolated linearly between consecutive positions. The selected indices were

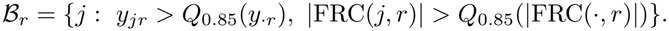

A score equal to its threshold was excluded. The percentile applies to each measure separately. How many reads pass both thresholds depends on the overlap of their upper tails.

On chromosome 1, 15,946 of 106,304 projections exceeded the Power NSVC cutoff (1.11314 × 10^−5^) and 15,946 exceeded the curvature cutoff (460.7464). Only 311 projections satisfied both criteria (Figure 3b). They represented 308 distinct supports and comprised 96 intact reads and 215 projections of mixed reads. Across all chromosomes, 190,876 projections exceeded the centrality threshold, 190,581 exceeded the curvature threshold and 13,280 exceeded both.

### A.5 Origin And Order Of Selected Cis Contacts

The 1,272,610 projections came from 1,145,766 parent reads and represented 489,850 distinct chromosome-specific supports. Mixed-chromosome reads contributed 856,424 projections (67.30%) before selection and 9,528 (71.75%) afterwards. The other 3,752 selected projections were intact intra-chromosomal reads. Every selected projection retained its parent identifier.

Three mixed reads were selected on two chromosomes. We therefore obtained 13,277 distinct parents, including 9,525 mixed reads. Of the 13,277 parents, 462 also met the inter-chromosomal selection criteria. Counting each original molecule once across the two backbones gave

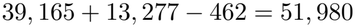

distinct read identifiers. For the overlapping reads, the entire mixed contact contributes to the inter-chromosomal backbone, while only its selected chromosome-specific portion contributes to a cis backbone.

Contact order affected the proportion of projections selected (Supplementary Figure S5a). No pairwise projection passed both thresholds, although pairs comprised 871,059 of 1,272,610 projections. The joint rule retained 1,345 of 262,592 triples and 3,253 of 90,221 fourth-order projections. At order ten it retained 39 of 49. Since parent reads had at most ten loci, a tenth-order projection could come only from an intact read. These differences in order motivated matching before comparing maps or genomic properties.

#### Compartment Composition

We distinguished the origin of a projection (intact or mixed parent) from the origin of its support (seen only on intact reads, only on mixed reads or on both). A triple observed once intact and once on a mixed read illustrates the distinction. The two projections differ in parent class but share the same support origin. Both characteristics entered the matching procedure.

In addition to chromosome, order and these two classifications, we matched the span interval ⌊*s/*5⌋ for span *s* in megabases, support multiplicity (1, 2, 3–4, 5–9 or at least 10) and the coverage tertile of the mean log(1 + *d*_*i*_) over member loci. Here *d*_*i*_ is the degree in the full chromosome-specific hypergraph. Complete compartment assignments and controls were available for 10,609 selected projections with parental i8 and 10,550 with each of the other references. We averaged the controls for each matched projection before averaging across selected projections.

### A.6 Sensitivity To The Selection Rule

#### Percentiles And Repeated Contacts

The median percentage retained across chromosomes decreased from 3.01% to 1.14% and 0.13% as both cutoffs increased from the 75th to the 85th and 95th percentiles (Supplementary Figure S5b). The 1.14% value gives each chromosome equal weight. Pooling all projections gives 13, 280*/*1, 272, 610 = 1.04%.

After additionally matching the single-score selections by exact genomic span, the median repeat fractions were 8.86% for Power NSVC, 10.72% for joint selection and 10.60% for absolute FRC (Supplementary Figure S5c). For example, 90 distinct supports among 100 selected projections give a repeat fraction of 10%, whether the ten additional observations are copies of the same support or are distributed over ten supports. After matching span, the joint and curvature selections differed by only 0.12 percentage points in their median repeat fractions.

#### Choice Of Centrality Function

We next kept the curvature scores and percentile rule fixed and changed the centrality function. Linear and Power NSVC selected 12,947 and 13,280 projections, respectively, with no pairwise contacts. Of the 25,546 projections selected with Max NSVC, 19,086 were pairwise. All 37,168 selected with Log–exp were pairwise. We consequently matched controls separately for each function (Methods 4.11).

With Power NSVC we matched 10,801 projections in each group. For each Hi-C reference, the backbone map had a higher median correlation than its control on 18 chromosomes. Chromosomes 19 and X were the exceptions. Linear NSVC also yielded positive median differences, whereas Max and Log–exp gave negative median differences (Supplementary Table S2). These comparisons depend both on how the contacts rank and on which orders are represented in the resulting backbone.

#### Power Exponents

We held *b* = *d* = 0.5 and varied one exponent at a time. We used *a* ∈{1.00, 1.56, 1.90} with *c* = 2.02, or *c* ∈ {1.50, 2.02, 2.50} with *a* = 1.56. The five settings gave median paired differences in Pearson *r* of 0.059–0.095 for i8, 0.058–0.098 for pooled F1 2-1 and 0.039–0.078 for F121-6 (Supplementary Figure S7c). The largest differences occurred at *c* = 1.50. The median chromosome-wise Jaccard similarity of this selection to the preset Power selection was 0.972. The settings therefore changed relatively few selected reads. We retained the same preset exponents for the three cell lines.

### A.7 Interpretation Of The Genomic Enrichment Comparisons

The distributions in Supplementary Figure S4 describe the inter-chromosomal backbone before matching. For example, 1,935 of 39,165 selected reads (4.94%) and 142,388 of all 1,483,926 inter-chromosomal reads (9.60%) contained no annotated gene. Longer lists of member loci provide more opportunities to overlap a gene or to include a locus with a high signal. The contributing chromosomes also differ in their representation in the backbone. We therefore compared genomic signals between reads of the same order involving the same set of chromosomes (Methods 4.10). Of 39,165 backbone reads, 37,845 had an eligible control.

For each matched pair we compared the maximum signal among the loci of the selected read with the corresponding maximum for its control. The mean signal in a group and the median difference between matched reads describe different aspects of this distribution. In particular, a few loci with large signals can influence the mean of many reads because the same locus may occur in multiple contacts.

RNA-seq track 4 illustrates this effect (Supplementary Figure S3k). The median paired difference was +0.008, whereas the mean maxima were 1.868 for backbone reads and 2.670 for controls (Supplementary Table S1). The largest signal, approximately 2,039, was the maximum on 29 selected reads and 44 controls. The 15 additional occurrences in controls contributed 15 × 2, 039*/*37, 845 ≃ 0.81 to the difference in means, comparable with the total difference of 0.802. We restricted the RNA-seq display to the whisker range to show the central distributions and retained all observations in the calculations. The RNA-seq comparisons therefore provide little basis for inferring uniformly higher expression at backbone contacts.

### A.8 Distance-Stratified Map Comparisons

Full-map Pearson correlation includes differences between genomic separations. To compare pairs at the same separation we used the stratum-adjusted correlation coefficient (SCC) of HiCRep [41]. We set the main diagonal to zero and smoothed the maps with a 3 × 3 mean filter on the physical 1-Mb grid. For the comparison among Hi-C references we used centers with complete neighborhoods. The F15 and GM12878 comparisons used the full chromosome grid and averaged over available entries at chromosome boundaries.

At separation *k*, we removed positions at which both smoothed values were zero. We obtained the Pearson correlation *r*_*k*_ of the remaining *n*_*k*_ paired counts, omitting strata with fewer than two entries or with a constant vector. We calculated

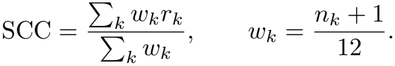

The weight follows from multiplying the sample variance of 1*/n*_*k*_, 2*/n*_*k*_, …, 1 by *n*_*k*_. Ranks enter the weighting, while *r*_*k*_ uses the smoothed counts. We summarized 1–5 Mb over 19 autosomes for the references. For the two independent applications we included chromosome X and assessed 1–5 and 1–20 Mb. The latter range includes the first five strata.

## Appendix B Intra-chromosomal Backbone Comparisons In F15 And GM12878

### B.1 Discovery And Test Data

We derived and evaluated a separate backbone for each cell line (Methods 4.12). In F15, 2,441,172 reads from the first scNanoHi-C library yielded 2,003,156 cis projections. We selected 31,220 projections representing 3,904 distinct supports. The two test libraries contained 4,915,820 reads from 192 cells [22]. Thus the discovery and test data came from different cells measured with the same assay.

In GM12878, the bulk Pore-C libraries contributed 11,267,080 DpnII, 691,920 HindIII and 63,081,229 NlaIII reads after filtering [8]. We pooled reads without rescaling the libraries, so NlaIII contributed 84.1% of the discovery pool. Of 65,628,088 cis projections, 1,677,850 were selected, representing 1,085,152 distinct supports. We used 2,065,122 scNanoHi-C reads from 24 cells for comparison [22]. A complete match in this case required the same set of bins to be observed across two assays.

### B.2 Recurrence Of A Complete Contact And Coverage Of Its Pairs

Consider a fourth-order cis support *E* = {*i, j, k, l*} in the discovery data. Suppose a test cell contains two projections {*i, j, k*} and {*j, k, l*}. Together they cover five of the six pairs of *E*, since {*j, k*} occurs in both and {*i, l*} in neither. We assign a pair coverage of 5*/*6 in this cell. Neither projection supplies an exact match for *E*. Even the additional observation of { *i, l*} would raise coverage to one while leaving the complete support unobserved.

For each selected multiway support we sought nonselected supports on the same chromosome with the same order and multiplicity, and in the same span and locus coverage groups. We subtracted the multiplicity of the support from the degree of each of its loci before assessing coverage. This gives the number of other contacts in which each locus participated. In a group with *b* selected and *u* control supports, we assigned each control weight *b/u*, so that the two groups contributed equal total weight. For example, if two selected supports matched eight controls, each control contributed one quarter as much as an individual selected support.

Controls were available for 1,283 of 2,261 multiway backbone supports in F15 and 1,078,768 of 1,085,148 in GM12878. The F15 comparison was particularly influenced by fourth-order contacts, which accounted for 1,032 of the 1,283 matched supports. Their mean pair coverage was 45.38% for the backbone and 32.07% for controls (Supplementary Table S3). At order three, the direction was reversed in both cell lines. In GM12878 the difference in pair coverage also diminished at high orders and was slightly negative at order ten. The overall difference therefore depends in part on the distribution of contact orders.

### B.3 Dependence On The Spacing Of Member Loci

Matching the span constrains the two outermost loci. The remaining loci can have quite different separations. For example, two fourth-order supports with bin starts (0, 1, 9, 12) and (0, 4, 8, 12) Mb both span 12 Mb. Their shortest separations are 1 and 4 Mb, respectively. If close pairs are detected more frequently, this difference alone can contribute to the coverage of a support.

For ordered bin positions *x*_1_ *<* … *< x*_*k*_, we therefore also matched the minimum gap min_1≤*i<k*_(*x*_*i*+1_ − *x*_*i*_). This retained 1,225 selected supports in F15 and 1,078,388 in GM12878. In F15, mean pair coverage was 46.28% for selected supports and 36.23% for controls. In GM12878 the corresponding values were 29.86% and 28.70%. The difference in GM12878 decreased from 3.43 to 1.16 percentage points, largely because the mean coverage of the controls increased. The additional matching also changed which supports had an eligible control. The two differences therefore cannot be used to attribute a precise fraction of the effect to the shortest gap.

### B.4 Agreement With The Pooled Single-Cell Maps

For the map comparisons we included pairwise supports and retained all observed copies of each sampled support. In each matched group we sampled the same number of distinct supports from each side without replacement. Because order and multiplicity were matched exactly, the two maps received the same numbers of read observations and pair contributions before coincident pairs were summed. Each map contained 2,723 supports (10,796 observations) in F15 and 1,034,960 supports (1,293,414 observations) in GM12878.

We compared the two maps with the same pooled test map in each of 30 draws per chromosome. For the full-map Pearson correlation the backbone had higher values on all 20 F15 chromosomes and 15 of the 23 GM12878 chromosomes. For HiCRep [41], the corresponding counts were 18 and 6 over 1–5 Mb and 14 and 0 over 1–20 Mb (Figure 4c,d,g,h). In F15 over 1–20 Mb, the two chromosome medians were 0.235 and 0.239. The median of the paired chromosome differences was +0.030. Subtracting two marginal medians need not give the median of the differences, since the chromosomes can rank differently in the two groups.

Pair coverage counts a locus pair once whenever the pair occurs in a test cell. In the pooled map, the number of observations of a pair also matters. A backbone can include pairs that occur in many cells while assigning quite different relative frequencies to those pairs. The lower GM12878 SCCs illustrate this distinction. The single-cell comparison supports greater average coverage of constituent pairs, with limited evidence for better agreement in their relative frequencies at fixed genomic separation. Repeated sampling of controls assesses sensitivity to the choice of matched supports. The test cells remain the same across draws.

## Appendix C Single-Cell Pore-C In F121-9 mESCs

Population Pore-C retains the combination of loci detected on an individual molecule, but the identity of the cell from which the molecule originated is lost when the cells are pooled. With scPore-C, we could examine which of these combinations were observed together in individual F121-9 mESCs. We first characterized the contacts measured in the four single-cell batches. We then asked at what level of genomic organization the pooled single-cell data resembled population Pore-C and how much the contact profiles varied among cells. We used only measured contacts for these comparisons. Supplementary Figures S6 and S8 summarize the observations. Supplementary Section D describes the subsequent augmentation of selected o4 cells.

### C.1 Read Depth And Locus Coverage

We obtained single-cell Pore-C (scPore-C) data from 380 cells, comprising 96, 92, 96 and 96 cells in batches o1–o4, respectively (Methods 4.3 and Supplementary Figure S8a). Batches o1–o3 came from a common preparation of F121-9 cells. Batch o4 came from a separate preparation. The sequencing run for o2 was interrupted and four of the 96 barcodes were missing. These differences in sample history and yield motivated the comparisons within batches described below.

The initial sequencing summary recorded 37.8 million passing reads and a mean read N50 of 1,095 bp. The 1-Mb contact maps contained 32,545,444 single-cell records, of which 3,976,477 mapped to a single bin. We excluded single-bin records when comparing the chromosome composition of contacts, since these records cannot produce an inter-chromosomal contact or a pair of distinct bins. We aligned the single-cell data to the 2,491 genomic loci retained in population Pore-C and determined the order of each read from the number of distinct remaining 1-Mb bins. Of 26,468,288 reads of orders 2–10, 10,208,218 had been flagged as potential duplicates within the same cell. Removing these reads left 16,260,070 observations (Methods 4.4).

The duplicate comparison used mapped monomers. Two reads that were distinguishable at the monomer level could still occupy the same set of 1-Mb bins. We therefore retained the number of reads for each support when estimating contact frequencies. When asking how many different contacts were observed in a cell, we counted each support once. The 16,260,070 reads corresponded to 1,174,547 distinct supports counted separately within cells. Counting a support once across all 380 cells gave 986,256 distinct supports.

The number of filtered reads ranged from 4 to 360,393 per cell, with a median of 11,299. Read depth varied considerably among batches (Supplementary Figure S8h and Supplementary Table S4). The median read count in o1 was approximately 200 times that in o2. Although the four batches contained similar numbers of cells, o1 contributed 67.86% of all filtered reads. Pooling the reads therefore gave greater weight to the cells with the highest yields.

To examine how broadly the genome was sampled, we counted the cells in which a given locus occurred in at least one read. On average, a locus was detected in 57.51% of cells, with individual loci detected in 110–286 cells (Supplementary Figure S8d). The mean detection frequency was 58.30% for the 2,327 autosomal loci and 46.39% for the 164 loci on chromosome X. The detection of two loci in the same cell leaves open whether they occurred on the same molecule. This distinction becomes particularly important when evaluating combinations of three or more loci.

### C.2 Contact Order And Chromosome Composition

Of the filtered scPore-C reads, 9,562,738 (58.81%) contained at least three loci. The median contact order was three, as in population Pore-C. The fraction of higher-order reads varied from 34.82% in o4 to 69.04% in o2 (Supplementary Figure S6a). Thus, the batch with the highest fraction of higher-order reads also had the lowest median read depth.

Before filtering, 1,843,929 of 28,568,967 single-cell records involving at least two bins (6.45%) were confined to one chromosome. The corresponding fraction in population Pore-C was 410,439 of 2,383,466 (17.22%). The predominance of inter-chromosomal contacts was therefore apparent in both initial maps, with a greater imbalance in scPore-C.

After filtering, only 69,411 of the 16,260,070 scPore-C reads (0.43%) were confined to a single chromosome, compared with 416,186 of the 1,900,112 population reads (21.90%). Of the 69,411 intra-chromosomal reads, 55,890 were pairwise and 13,521 were higher order (Supplementary Figure S6b). The two datasets underwent different filtering steps, including within-cell duplicate removal only for scPore-C. Moreover, trimming excluded bins can change the chromosome classification of a read. We therefore cannot attribute the change in composition to any one step. The large number of multiway observations in scPore-C consequently yielded relatively few intact multiway contacts within individual chromosomes.

#### Whole Reads And Constituent Pairs

We distinguished the fraction of reads confined to a chromosome from the fraction of their constituent locus pairs in cis. For read *j* of cell *c*, let *k*_*j*_ denote the contact order and *k*_*jr*_ the number of loci on chromosome *r*. We obtained the cis and trans counts and their ratio by clique expansion,

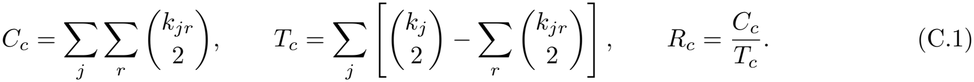

A read containing two loci on chromosome 1 and one on chromosome 7 is inter-chromosomal. It contributes one cis pair and two trans pairs. A second observation of these three loci contributes the same counts again. In contrast, each read enters the intra- or inter-chromosomal read fraction only once, regardless of its order.

This difference explains why the batches have different rankings in Supplementary Figure S8e–g. Batch o4 had the highest median fraction of intra-chromosomal reads (2.83%), whereas o2 had the highest median cis/trans pair ratio (0.03008). Across all cells, clique expansion gave 473,159 cis and 67,177,017 trans pair observations. Their ratio (0.00704) gives greater weight to cells contributing more trans pairs. For comparison, the filtered population map contained 2,816,173 cis and 8,824,251 trans observations, giving a ratio of 0.31914. The median of the 380 individual scPore-C ratios was 0.01331.

### C.3 Agreement Between Pooled scPore-C And Population Pore-C

We first pooled single-cell reads and compared the clique-expanded maps at 1 Mb resolution (Supplementary Figure S8b). We next summed the counts between each pair of chromosomes (Supplementary Figure S8c). A read containing *k*_*jr*_ and *k*_*js*_ loci on chromosomes *r* and *s* contributes *k*_*jr*_*k*_*js*_ observations to that chromosome pair. Across the 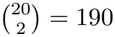 pairs, the Pearson correlation between log_10_(1 + *C*) counts in the two datasets was *r* = 0.972 (Supplementary Figure S6d). Both datasets therefore tended to assign high counts to the same chromosome pairs. The two triangles in the maps use separate color scales. The correlation compares relative counts across chromosome pairs and is insensitive to the positions of the contributing loci within each pair of chromosomes.

We next required the complete set of bins on a single read to agree between datasets. For example, contacts {*A*_1_, *A*_2_, *B*_3_} and {*A*_1_, *A*_3_, *B*_4_} each contribute two observations to chromosome pair (*A, B*). They share one locus and no constituent locus pair. These contacts contribute equally to the chromosome-pair count and are distinct in the comparison of complete supports.

Let *P*_*k*_ and *S*_*k*_ denote the sets of distinct supports of order *k* in population Pore-C and pooled scPore-C, respectively, before chromosome projection. We counted the intersection at each order and expressed it as a fraction of the union,

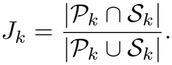

Of 63,295 shared supports, 62,567 (98.85%) were pairwise. The overlap decreased from 8.38% of the union at order two to 0.096% at order three and 0.0063% at order four (Supplementary Figure S6c and Supplementary Table S6). We detected no complete match among the 446,434 population and 192,538 single-cell supports of orders five through ten. For a higher-order contact to recur by this definition, every member must be sampled together and the read must contain no additional bin. Differences in sampling depth and contact order therefore limit what we can infer about the absence of a particular configuration in a cell.

Of the 627,739 distinct multiway supports in pooled scPore-C, 728 (0.116%) had an exact population counterpart. Thus, even after pooling all cells, the close agreement in chromosome-pair counts provided little information about which loci were grouped on individual molecules. This distinction also underlies the separate comparisons of complete contacts and their constituent pairs in F15 and GM12878 (Supplementary Section B).

### C.4 Variation Among Single Cells

We asked how much two samples from the same cell differed at the sequencing depth available for comparisons among cells. The 16,190,659 inter-chromosomal reads gave 1,118,332 distinct supports counted separately within cells. We used these supports so that repeated observations of one support within a cell would not dominate its profile. Let *K*(*E*) be the set of chromosomes represented in support *E*. For a sample *D* of *m* supports, we defined

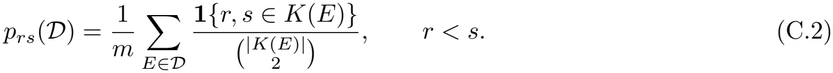

A support spanning two chromosomes contributes its full weight to one pair. A support spanning three chromosomes contributes one third to each of the three pairs. Consequently, each support has the same total weight, and the 190 entries of *p* sum to one. This weighting differs from the raw pair counts used for the pooled maps.

We measured the difference between two profiles by the Hellinger distance

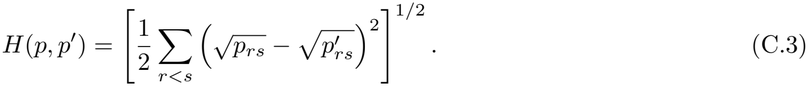

The distance is zero for identical profiles and one when the two profiles have no chromosome pair in common. Even two samples from the same cell can differ appreciably when individual pairs are represented by only a few supports.

For each cell we drew two disjoint samples of 456 supports without replacement. This required at least 912 distinct inter-chromosomal supports, a criterion met by 237 of the 380 cells. For comparison, samples of 200 supports would have retained 282 cells and samples of 1,000 would have retained 159. The depth requirement had the largest effect on o2, where only 16 of 92 cells contributed to the comparison at the chosen depth.

#### Paired Comparisons Within Each Batch

In repetition *t*, denote the two profiles of cell *c* by 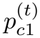 and 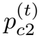. We randomly ordered the eligible cells of each batch and assigned each cell the next cell in this ordering, wrapping the last to the first. Denote this partner by *π*_*t*_(*c*). We used the same first sample for the two comparisons,

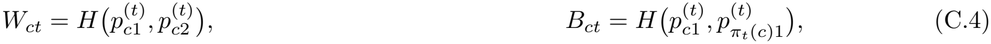

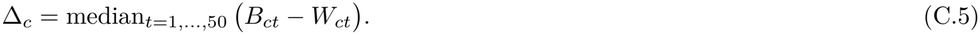

We repeated both sampling and partner assignment 50 times (random seed 13). Supplementary Figure S6e connects the medians of *W*_*ct*_ and *B*_*ct*_ for each cell. In calculating Δ_*c*_ we subtracted the two distances within each repetition before taking the median. The difference between the plotted medians can therefore differ slightly from Δ_*c*_.

The median paired difference was positive in 235 of 237 cells, including all eligible cells of o1, o2 and o3 and 40 of 42 cells of o4 (Supplementary Table S5). Batch o4 had the largest median between-cell distance (0.319) and also the largest within-cell distance (0.294). The largest median paired difference occurred in o3 (0.067), where the within-cell distance was smaller (0.218). These comparisons illustrate why the between-cell distance alone gives an incomplete description of cell-to-cell variation.

For most cells, the variation between cells exceeded the variation obtained by splitting the observations from a single cell. The two comparisons used identical sampling depths and drew on the same batch. Differences in locus coverage, chromosome representation and other cell-specific technical effects can still contribute to the observed variation. The repeated draws describe sampling variation conditional on the observed contacts of a cell. They do not constitute independent biological replicates.

### C.5 Selection Of Cells For Intra-chromosomal Backbone Augmentation

We chose o4 for the cis application because it contributed 34,859 of the 69,411 intra-chromosomal reads (50.22%) despite accounting for only 12.67% of all scPore-C reads. The 34 cells with at least 10,000 filtered reads accounted for 1,929,088 of the 2,059,767 reads in this batch. This selection used total read depth. The preceding variation analysis used the number of distinct inter-chromosomal supports and included cells from all four batches. All 34 cells were among the 42 o4 cells eligible for the variation analysis.

After chromosome projection, the 34 cells contributed 30,589 intact cis contacts and 25,138 additional cis projections from mixed-chromosome reads. Thus, restricting the analysis to intact reads would have discarded 45.11% of the available cis observations. Counting each chromosome-specific support once per cell yielded 40,372 observations, of which 36,262 were pairwise. We used the population cis backbone to ask which multiway groupings were compatible with these sparse observations (Supplementary Section D).

## Appendix D Backbone-Guided Augmentation Of scPore-C

Higashi has shown how information shared across cells can help address sparse sampling in single-cell Hi-C [43]. Here we asked a more specific question. Given a set of loci selected by the population cis backbone, how compatible is their proposed grouping with the contacts measured in a particular cell? The population backbone supplied the sets of loci to consider. We used the observed single-cell contacts to learn how well the other members of a contact predicted a missing locus. We describe these two steps separately because a proposed contact can contain loci that were observed in different combinations, or even loci that were undetected in the cell.

### D.1 Observed Supports And Missing-Locus Prediction

Let *V* denote the common set of 2,491 loci and *O*_*c*_ the distinct supports observed in cell *c*. We used the original, unprojected supports in *O*_*c*_, including both intra- and inter-chromosomal contacts. Thus a read containing loci on two chromosomes was available as one observation in the model. The chromosome projection in Figure 5 was used to compare observed and proposed cis contacts.

Given an observed support *E* of order at least three, we masked one member *v* and denoted the remaining set by *A* = *E* \ { *v*} . We refer to *A* as the anchor. For example, a read {*i, j, k*} supplies the query {*i, j*} when *k* is masked. We trained the model to assign a high conditional probability to *k* among all loci outside {*i, j*} . The pair {*i, j*} need not have occurred independently on another read.

The context ℋ_*c*_ ⊆ *O*_*c*_ comprises the observed supports available to answer the query. During training we removed the queried support and any larger support containing it. More precisely, for the set *Q*_*c*_ of complete contacts queried for cell *c* in the current training batch, we used

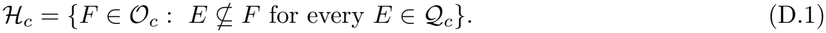

This exclusion prevents a second, larger observation from giving the complete answer directly. Independently measured proper subsets remained available. We defined the degree of locus *v* in the context by *d*_*c*_(*v*) =|*{F* ∈ ℋ_c_ : *v* ∈*F*}| . Each distinct support contributed once. Neither the population backbone nor a cell identifier entered model training.

### D.2 Representing Loci And Their Incident Contacts

#### Shared Locus Features

Each locus *v* was represented by a vector *b*_*v*_ of dimension *d* = 48, shared across cells. Let *p*_*v*_ be its bin-center position in megabases along the chromosome and *t*_*v*_ = *p*_*v*_*/* max {1, max_*u*∈*V*_ |*p*_*u*_|}. The positional features were

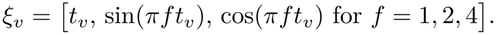

We added a learned locus embedding, a learned chromosome embedding and a linear projection of these seven features without a bias term. We then applied layer normalization. The sinusoidal terms provide positional information at several scales [37].

#### Cell-Specific Locus Features

We first combined information from loci belonging to the same support. We then used these support representations to update each locus according to its incident contacts in that cell [6, 42]. With brackets indicating concatenation and means and maxima taken componentwise, we calculated

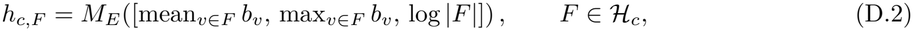

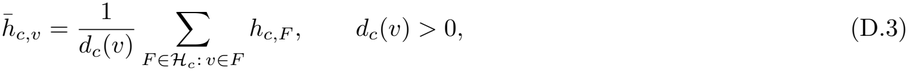

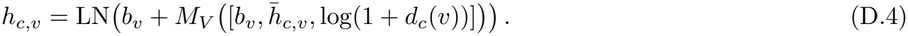

Here *M*_*E*_ and *M*_*V*_ are separate feedforward networks, each with two affine layers of dimensions (2*d*+1) →*d*→ *d* and a Gaussian error linear unit between the layers. Layer normalization (LN) acts on each feature vector separately. For an uncovered locus, we set *h*_*c,v*_ = *b*_*v*_. Thus two cells have the same starting representation for a given locus, but the other loci with which it was measured can affect its updated representation. This calculation uses the incidence of each intact contact and preserves the distinction between a multiway read and a collection of pairs.

### D.3 Using The Other Members Of A Contact

#### Representation Of The Anchor

We applied the same set encoder to {*b*_*v*_ : *v* ∈*A*} and {*h*_*c,v*_ : *v* ∈*A*} to obtain a shared representation *s*(*A*) and a cell-specific representation *l*_*c*_(*A*), respectively. Four self-attention heads allowed each member to contribute according to its relation to the remaining members [19, 37]. For each head, linear maps gave query, key and value matrices *Q, K, U* with one row per locus and *d*_*h*_ = 12 columns. The output of the head was

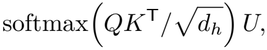

with the softmax applied across each row. We concatenated the outputs of the heads, projected to dimension *d* and applied a feedforward network of dimensions *d* →2*d*→ *d*. Each of the attention and feedforward steps included a residual connection and layer normalization. We averaged over anchor members, excluding padding. Reordering the members therefore leaves the summary unchanged.

#### Other Contacts In The Same Cell

For each member of *A*, we retrieved up to eight incident supports at evenly spaced positions in the lexicographically ordered list of their locus identifiers. We formed their union *ℛ*_*c*_(*A*), counting a support shared by several anchor members once. Using learned linear projections *Q*_*R*_, *K*_*R*_, *V*_*R*_, we calculated

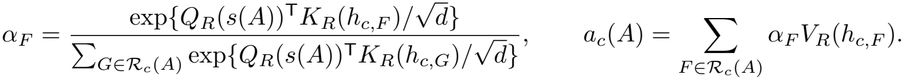

We set *a*_*c*_(*A*) = 0 when no incident support was available.

#### Conditional Distribution Of The Missing Locus

Let *ρ*_*c*_(*A*) = |{*v* ∈ *A* : *d*_*c*_(*v*) *>* 0}|*/*| *A*| denote the fraction of the anchor observed in the cell. With ⊙ denoting componentwise multiplication, we formed the two queries

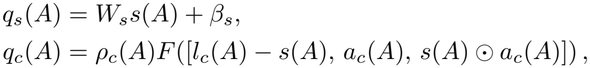

where *F* has dimensions 3*d* → *d* → *d*. For each possible missing member *u* ∉ *A* we computed

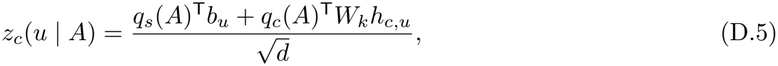

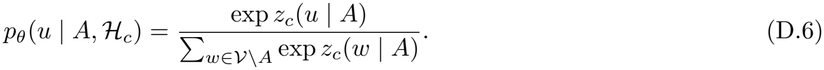

The shared component can contribute even when the anchor has little coverage. The cell-specific component vanishes when none of the anchor members were observed. The denominator includes uncovered loci and loci on other chromosomes. We restricted the set of complete candidates to cis contacts at the subsequent ranking step.

### D.4 Model Training

Of the 380 cells, 322 contained at least 100 distinct observed supports. We fitted one model to these cells. Pairwise contacts contributed to the context, while contacts of orders 3–10 supplied the training examples. In each epoch we sampled up to 144 examples per eligible cell, stratified by order and intra- or inter-chromosomal origin. For each example we masked one member uniformly at random and minimized the mean of

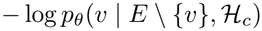

using the exclusions in Eq. (D.1). We recomputed the context representations after each parameter update. Over 12 epochs, the model received 542,172 queries drawn from 217,467 distinct combinations of cell and support. The same set of loci in two cells provided two observations with potentially different contexts.

We used AdamW [24] with learning rate 10^−3^, weight decay 10^−4^, batch size 12, gradient norm limit 5 and random seed 150731. We applied dropout with probability 0.1 during training and disabled it when scoring candidates. Model parameters were fixed for the o4 application. All 34 cells used in this application had participated in training. Excluding a queried support from the training context addresses direct disclosure of its members within that query. It does not make these cells an independent test cohort.

### D.5 Selecting Population Candidates For Each Cell

All 34 cells contained at least 1,000 distinct supports and covered at least half of the 2,491 reference loci. For each cell we considered the 11,699 distinct supports represented by the 13,280 selected F121-9 cis projections. We returned to the complete observed context *ℋ*_*c*_ = *O*_*c*_ and kept it fixed throughout ranking.

#### Eligibility And Population Score

For a candidate *E*, we required at least ⌈|*E*|/2⌉ member loci to have been observed somewhere in the cell. We excluded *E* if *E* ⊆ *F* for any *F* ∈ *O*_*c*_. This criterion also removes a cis grouping already present within a larger mixed-chromosome read. Observing the same members across several separate reads leaves the candidate eligible.

For a score *z* evaluated on a group of *n* supports, write *R*(*z*) = (*r*(*z*) −0.5)*/n*, where *r*(*z*) is the ascending rank with tied values assigned their mean rank. We defined the population score

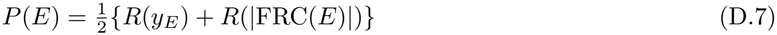

using Power NSVC and absolute mean curvature among the distinct backbone supports of the same chromosome and order. Identical projections had the same scores. Grouping them at this step gave each candidate one place in the ranking.

#### Shortlisting And Cell Score

Within each cell and order, we pooled eligible candidates across chromosomes. We took up to 250 with the highest population scores and up to 250 with the highest mean log(1 + *d*_*c*_(*v*)) over member loci. When the lists overlapped, we filled the remaining positions from the degree ranking until we reached 500 candidates or exhausted the eligible set. These criteria allow both population structure and coverage in the cell to influence which candidates receive a model score.

We masked each member in turn and calculated

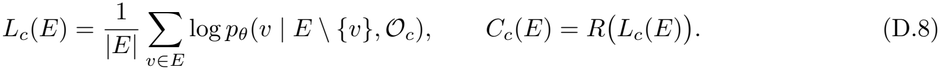

The rank for *C*_*c*_ was computed within the shortlist for this cell and order. In each query the anchor consists of the other members of the candidate. It can be supplied to the model even if that exact anchor was never observed. Averaging over all members avoids choosing a single locus to represent the compatibility of the entire set.

We retained up to 100 candidates of each order by decreasing [*P* (*E*) + *C*_*c*_(*E*)]*/*2, resolving ties by the ordered locus identifiers. Both components are relative ranks, with different comparison groups. A cell score of 0.89 places the candidate near the 89th percentile of its shortlist. It gives no estimate of the probability that the contact occurred in the cell. We scored every candidate against the same observed data for its cell, without feeding earlier proposals back into the model.

#### Effect Of The Order-Specific Limit

The 34 cells and 11,699 population supports provided 397,766 potential assignments. Thirteen were already contained in observed reads and a further 17,361 failed the locus coverage requirement. Of 380,392 eligible assignments, 110,276 were scored and 25,096 were retained (Supplementary Table S7). Each cell reached the limit for orders three to nine. Only 39 tenth-order supports were available, so every eligible tenth-order candidate passed irrespective of rank.

### D.6 Interpretation Of The Proposed Contacts

#### A Sixth-Order Contact On Chromosome 1

Cell o4b67 had 360,393 filtered reads, including 9,209 reads confined to one chromosome. Within the chromosome 1 interval [161, 169) Mb, the observed projections gave 11 distinct pairwise supports and one third-order support (Figure 5b). Denoting each bin by its start in megabases, the observed triple was {165, 166, 167} . Both {165, 166} and {166, 167} were also measured on separate reads. Clique expansion of the triple contributes these two pairs again and adds {165, 167} . Counting the three pairs of the triple as three additional distinct pairs would therefore overstate the observed coverage.

The candidate *E* = {162, 163, 164, 165, 166, 167} had *P* (*E*) = 0.9385 and *C*_*c*_(*E*) = 0.8890. Its combined score of 0.9137 placed it 12th among the 500 sixth-order candidates in this cell (Figure 5a). Nine of the 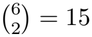 constituent pairs were already observed. The six additional pairs were

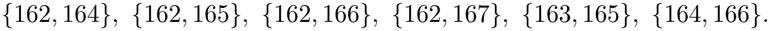

The example illustrates two different consequences of adding a column to the incidence matrix. The column specifies one possible grouping of all six loci, and its pairwise projection adds six entries to the contact map. The nine pairs already observed provide partial evidence for the proposed grouping. They could also arise from separate contacts in the absence of a six-way interaction.

#### Observed And Proposed Pairs

For a collection of supports *U*, let 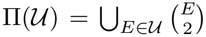 be its set of distinct unordered locus pairs. With *U*_*c*_ and *A*_*c*_ denoting the observed and proposed cis supports of a cell, respectively, the newly introduced pairs are Π(*A*_*c*_) ∖ Π(*U*_*c*_). On chromosome 1 of o4b67, the 1,208 observed supports contained 1,285 distinct pairs. The 24 proposals contained 362 distinct pairs, 70 of which were already observed. The remaining 292 are shown in red in Figure 5d. A pair introduced by several proposals is counted only once.

#### Dependence On The Observations Available

The 25,096 proposals represented 2,222 distinct population supports across the 34 cells. For 16,392 proposals, every member locus had been detected somewhere in the target cell. The other 8,704 included at least one undetected locus. In the latter group, the shared locus representation contributes information about loci for which a cell-specific update could not be computed. The two groups differ in how much direct support the observed cell can provide.

When we searched the original, unprojected reads from all 380 cells, only two of the 2,222 distinct proposed supports occurred as complete reads in any cell. Both were fourth order and together accounted for five of the 25,096 assignments. A set of loci can still occur within a larger contact or as a chromosome-specific projection. Consequently, the search for an exact match across all cells and the exclusion of candidates already contained in a target cell answer different questions.

The number of observed cis supports ranged from 263 to 10,757 per cell, whereas the number proposed ranged from 734 to 739. Consequently, proposals accounted for 6.4–73.6% of the combined supports and exceeded the observations in 18 cells (Figure 5c). This fraction depends directly on read depth and the imposed limit. We retained the origin of each contact so that all comparisons of observed cells could be made independently of these additions. Whether a proposed contact was present in an individual cell remains to be determined.

## Appendix E Supplementary Tables

**Table S1:** Genomic Features Of Matched Inter-Chromosomal Contacts. Each row compares the maximum signal per read in 37,845 pairs. The ratio is the backbone mean divided by the control mean. The difference is the median of the paired differences (backbone minus control). Adjusted *P* values are from the two-sided signed-rank comparisons across 12 tracks. Contacts sharing loci are dependent.

| Track | Backbone mean | Control mean | Ratio | Difference | Adjusted *P* |
|---|---|---|---|---|---|
| CTCF | 1.178 | 0.986 | 1.195 | 0.189 | < 10<sup>−300</sup> |
| RNA-seq 1 | 1.595 | 2.171 | 0.734 | 0.006 | 2.41 × 10<sup>−9</sup> |
| RNA-seq 2 | 1.626 | 2.093 | 0.777 | 0.049 | 2.79 × 10<sup>−28</sup> |
| RNA-seq 3 | 0.914 | 1.118 | 0.817 | 0.004 | 0.022 |
| RNA-seq 4 | 1.868 | 2.670 | 0.699 | 0.008 | 1.82 × 10<sup>−25</sup> |
| RNA-seq 5 | 1.448 | 1.628 | 0.889 | 0.080 | 1.52 × 10<sup>−55</sup> |
| ATAC-seq 1 | 0.817 | 0.770 | 1.061 | 0.046 | < 10<sup>−300</sup> |
| ATAC-seq 2 | 0.784 | 0.719 | 1.091 | 0.059 | < 10<sup>−300</sup> |
| ATAC-seq 3 | 0.821 | 0.756 | 1.085 | 0.059 | < 10<sup>−300</sup> |
| H3K27ac | 1.255 | 1.115 | 1.126 | 0.153 | < 10<sup>−300</sup> |
| H3K27me3 | 0.950 | 0.896 | 1.060 | 0.058 | < 10<sup>−300</sup> |
| Pol II | 1.439 | 1.186 | 1.213 | 0.237 | < 10<sup>−300</sup> |

**Table S2:**
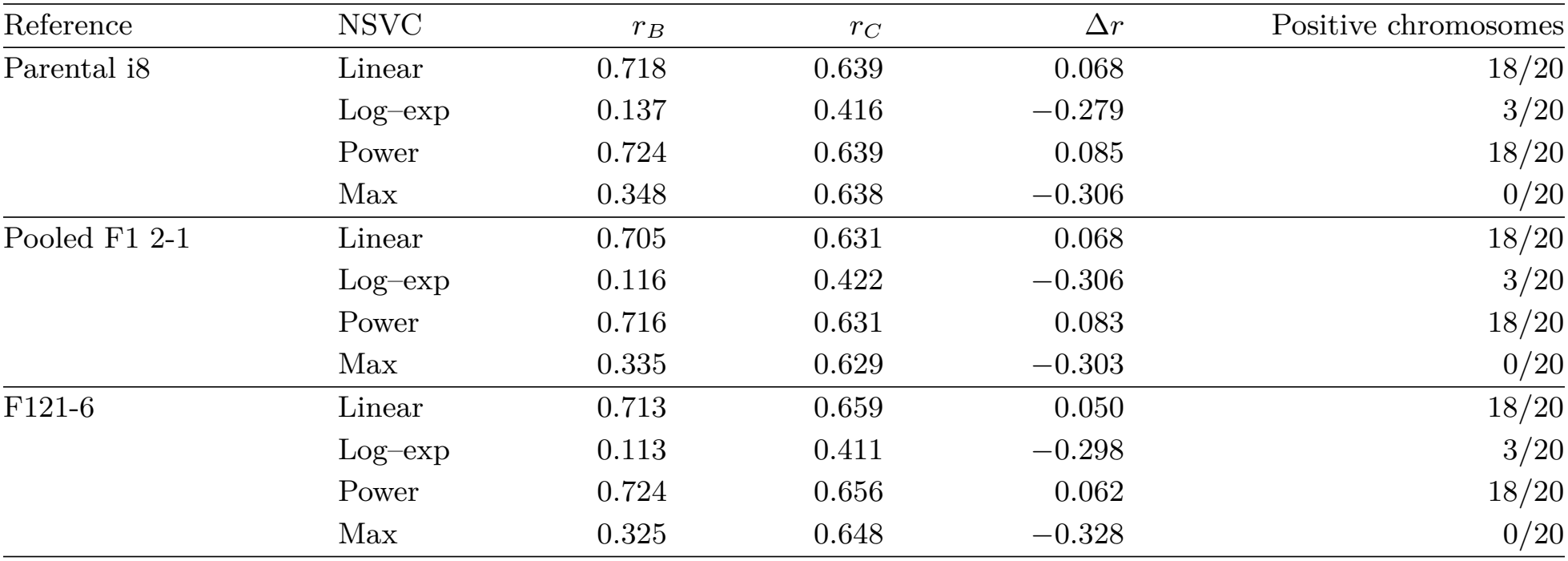
Cis Backbone And Matched Control Correlations With Hi-C. *r*_*B*_ and *r*_*C*_ are the median chromosome-wise Pearson correlations for backbone and controls, respectively. Δ*r* is the median of paired differences, calculated within each draw, then summarized over 40 draws and 20 chromosomes. The last column counts chromosomes with positive median differences.

| Reference | NSVC | *r<sub>B</sub>* | *r<sub>C</sub>* | Δ*r* | Positive chromosomes |
|---|---|---|---|---|---|
| Parental i8 | Linear | 0.718 | 0.639 | 0.068 | 18/20 |
|  | Log–exp | 0.137 | 0.416 | −0.279 | 3/20 |
|  | Power | 0.724 | 0.639 | 0.085 | 18/20 |
|  | Max | 0.348 | 0.638 | −0.306 | 0/20 |
| Pooled F1 2-1 | Linear | 0.705 | 0.631 | 0.068 | 18/20 |
|  | Log–exp | 0.116 | 0.422 | −0.306 | 3/20 |
|  | Power | 0.716 | 0.631 | 0.083 | 18/20 |
|  | Max | 0.335 | 0.629 | −0.303 | 0/20 |
| F121-6 | Linear | 0.713 | 0.659 | 0.050 | 18/20 |
|  | Log–exp | 0.113 | 0.411 | −0.298 | 3/20 |
|  | Power | 0.724 | 0.656 | 0.062 | 18/20 |
|  | Max | 0.325 | 0.648 | −0.328 | 0/20 |

**Table S3:** Recovery Of Multiway Cis Supports And Their Constituent Pairs. *N* is the number of distinct selected supports with eligible controls. Exact recovery requires the complete projection on one molecule in at least one test cell. Pair coverage is the mean percentage of constituent pairs observed per cell, averaged over supports and then over cells. Controls were weighted within matching groups. We show orders with at least one matched support.

|  |  |  | Exact recovery (%) |  | Pair coverage (%) |  |
| Data | Order | *N* | Backbone | Control | Backbone | Control |
|---|---|---|---|---|---|---|
| F15 | 3 | 146 | 63.70 | 65.67 | 49.91 | 51.56 |
|  | 4 | 1,032 | 8.43 | 3.84 | 45.38 | 32.07 |
|  | 5 | 104 | 0 | 0 | 34.40 | 23.72 |
|  | 6 | 1 | 0 | 0 | 32.88 | 30.17 |
|  | ≥ 3 | 1,283 | 14.03 | 10.56 | 45.00 | 33.61 |
| GM12878 | 3 | 154 | 18.83 | 20.12 | 35.95 | 40.14 |
|  | 4 | 184,113 | 0.5426 | 0.3446 | 38.84 | 33.40 |
|  | 5 | 311,071 | 0.0013 | 0.0016 | 31.28 | 26.18 |
|  | 6 | 244,719 | 0 | 0 | 28.31 | 25.24 |
|  | 7 | 170,760 | 0 | 0 | 25.64 | 24.05 |
|  | 8 | 104,359 | 0 | 0 | 24.26 | 23.51 |
|  | 9 | 49,857 | 0 | 0 | 23.46 | 23.25 |
|  | 10 | 13,735 | 0 | 0 | 22.90 | 23.13 |
|  | ≥ 3 | 1,078,768 | 0.0957 | 0.0622 | 29.86 | 26.43 |

Of the 180 F15 backbone supports observed in the test cells, 93 were third order and 87 were fourth order. In GM12878, 29 were third order, 999 were fourth order and four were fifth order. The larger number of test cells in F15, differences in sequencing depth and the use of different assays for discovery and testing in GM12878 preclude a direct comparison of the two recovery percentages across cell lines.

**Table S4:**
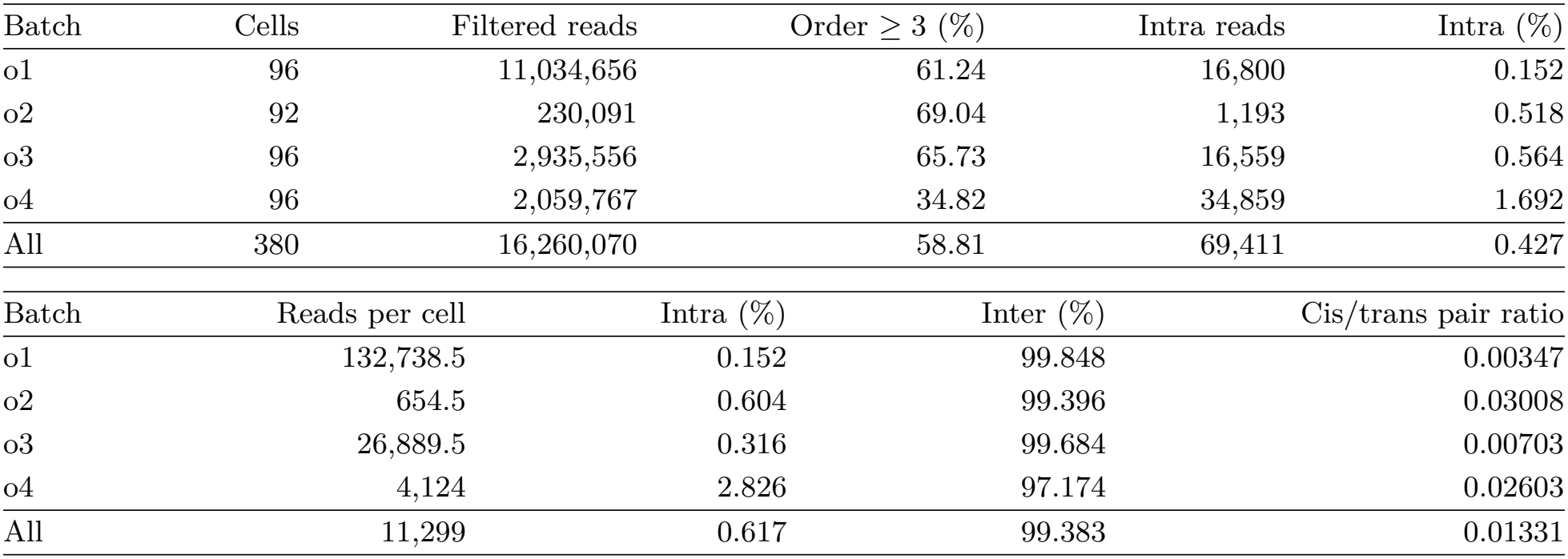
Read Depth And Chromosome Composition Of scPore-C. The first block pools reads within a batch. Higher-order reads contain at least three distinct 1-Mb loci. The two blocks summarize the same observations with different denominators. The second block gives the median of each quantity across individual cells, with cis/trans calculated after clique expansion. All percentages and ratios precede augmentation.

**Table S5:** Variation In Measured Chromosome-Pair Profiles. Each entry under Within, Between or Δ is the median of the cell summaries in that batch. Δ_*c*_ was calculated from distances paired within each repetition. *Positive* gives the number of cells with Δ_*c*_ *>* 0. Each sample contained 456 distinct inter-chromosomal supports. The last row pools cell summaries from all four batches, retaining within-batch partner assignments.

| Batch | Cells | Eligible | Within | Between | Δ | Positive |
|---|---|---|---|---|---|---|
| o1 | 96 | 90 | 0.2210 | 0.2533 | 0.0324 | 90 |
| o2 | 92 | 16 | 0.2041 | 0.2520 | 0.0493 | 16 |
| o3 | 96 | 89 | 0.2184 | 0.2871 | 0.0667 | 89 |
| o4 | 96 | 42 | 0.2938 | 0.3191 | 0.0251 | 40 |
| All | 380 | 237 | 0.2213 | 0.2730 | 0.0440 | 235 |

**Table S6:**
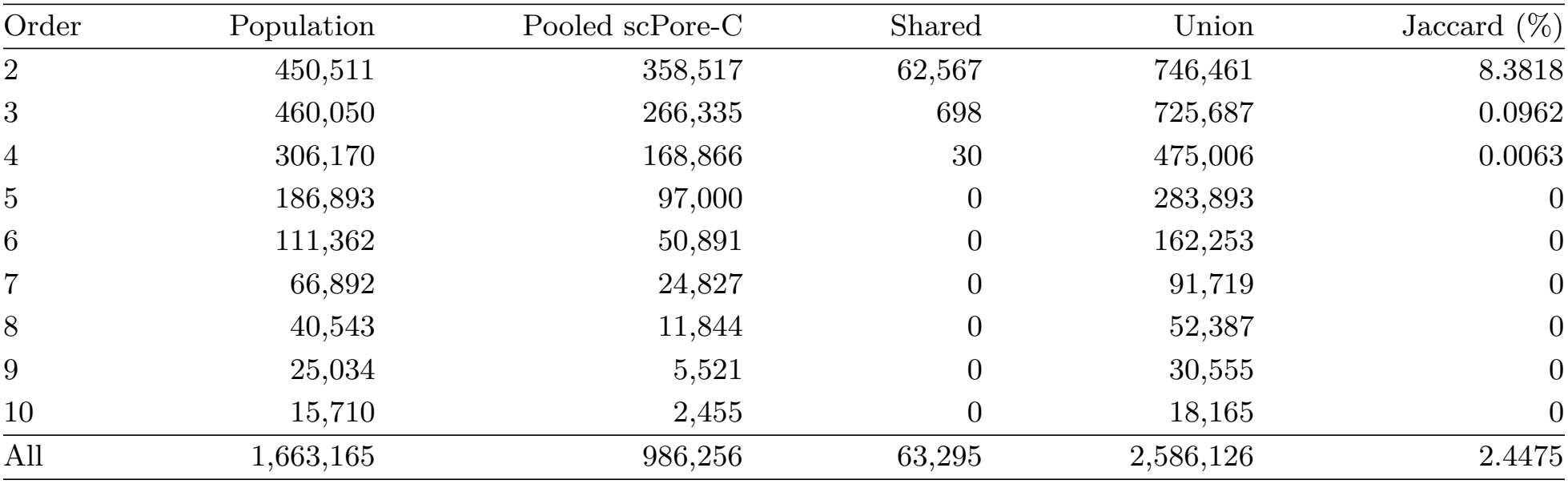
Complete Supports Shared By Population Pore-C And Pooled scPore-C. The population and single-cell columns each include the shared supports. Every distinct set of 1-Mb loci was counted once in each dataset, without projection onto individual chromosomes. The last column gives the intersection as a percentage of the union.

**Table S7:** Screening And Ranking Of Population Cis Backbone Supports In Batch o4. Population counts distinct supports available to each of the 34 cells. All other columns count combinations of a cell and a candidate. We first excluded supports contained in an observed read, then those with fewer than half of their member loci detected. The eligible candidates were shortlisted by population score and locus coverage. We scored up to 500 candidates and proposed up to 100 per cell and order.

| Order | Population | Contained | Low coverage | Eligible | Scored | Proposed |
|---|---|---|---|---|---|---|
| 3 | 689 | 7 | 2,094 | 21,325 | 16,873 | 3,400 |
| 4 | 2,386 | 6 | 2,662 | 78,456 | 17,000 | 3,400 |
| 5 | 3,215 | 0 | 6,532 | 102,778 | 17,000 | 3,400 |
| 6 | 2,800 | 0 | 2,528 | 92,672 | 17,000 | 3,400 |
| 7 | 1,627 | 0 | 2,606 | 52,712 | 17,000 | 3,400 |
| 8 | 725 | 0 | 604 | 24,046 | 17,000 | 3,400 |
| 9 | 218 | 0 | 305 | 7,107 | 7,107 | 3,400 |
| 10 | 39 | 0 | 30 | 1,296 | 1,296 | 1,296 |
| All | 11,699 | 13 | 17,361 | 380,392 | 110,276 | 25,096 |

The 25,096 proposals corresponded to 2,222 distinct population supports across cells. The numbers of distinct proposed supports at orders three through ten were 324, 409, 445, 357, 302, 201, 145 and 39, respectively. For comparison, the observed cis projections of the 34 cells gave 36,262 pairwise supports, 3,513 triples, 493 fourth-order, 96 fifth-order and eight sixth-order supports when counted separately within cells. No observed cis projection exceeded order six.

## Appendix F Supplementary Figures

**Figure S1:**
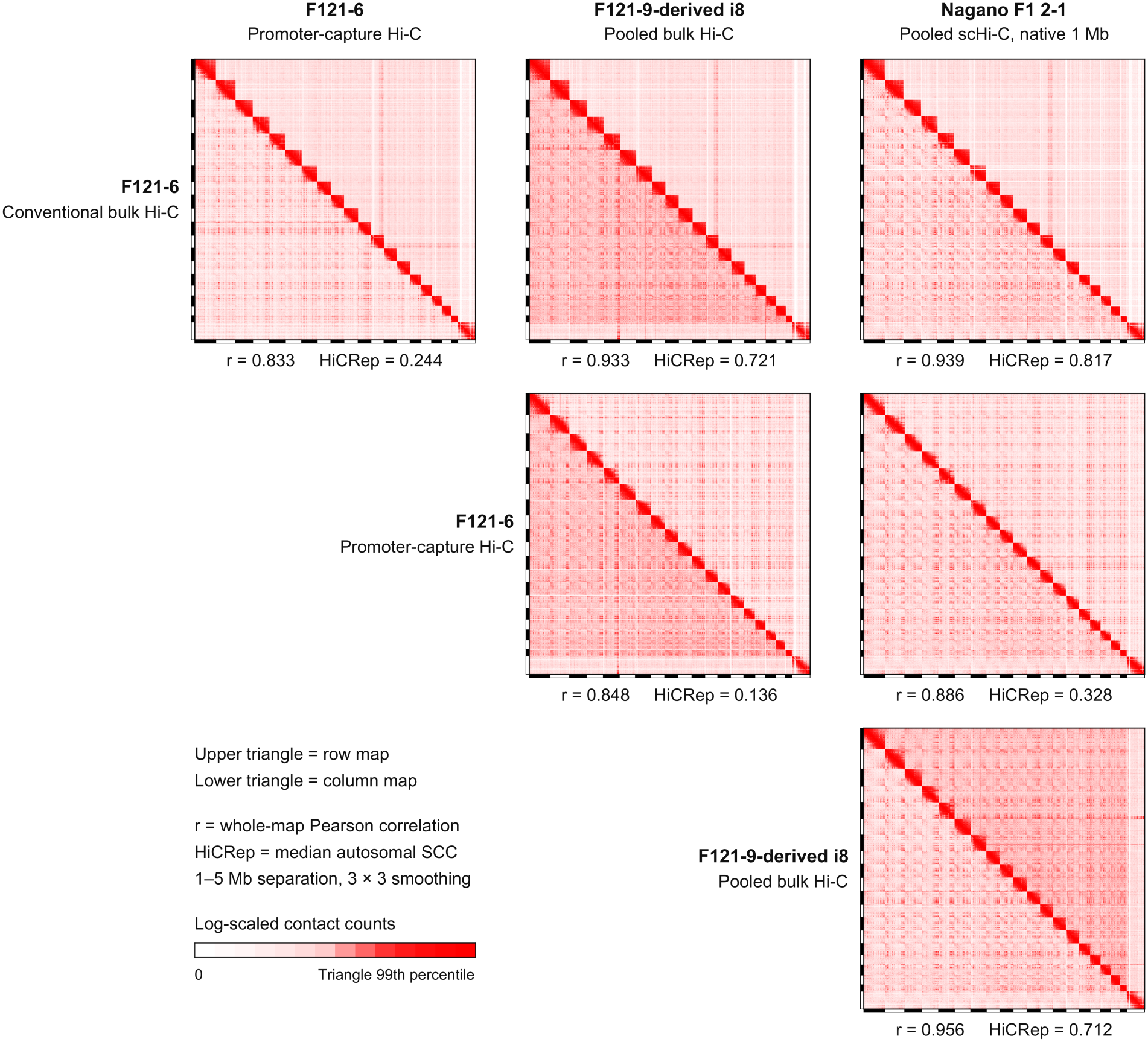
Comparison Of Hi-C Reference Maps At 1 Mb. The upper and lower triangles show the row and column maps, respectively, using bins matched for each comparison. Counts are displayed on a log_2_(*C* + 0.5) scale capped at the 99th percentile of each triangle. Pearson *r* uses raw off-diagonal counts genome-wide. HiCRep [41] gives the median autosomal stratum-adjusted correlation coefficient (SCC) at 1–5 Mb. Across the three genome-wide maps (F121-6 bulk Hi-C [13], parental i8 bulk Hi-C [7], and pooled F1 2-1 single-cell Hi-C [28, 38]), Pearson *r* ranged from 0.933 to 0.956 and the median SCC from 0.71 to 0.82. Comparisons involving F121-6 promoter-capture Hi-C [34] gave corresponding ranges of 0.833–0.886 and 0.14–0.33.

**Figure S2:**
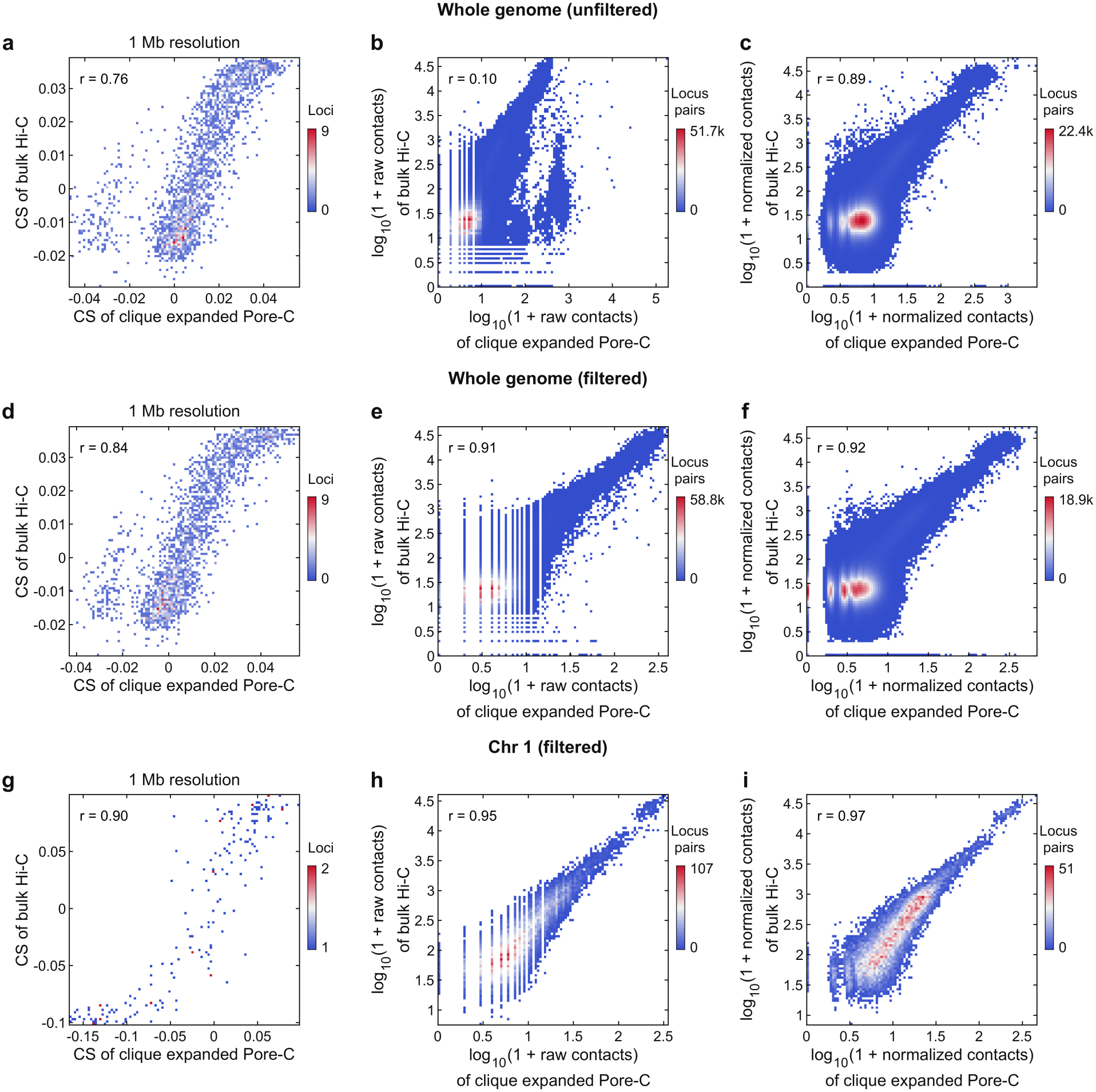
Compartment Scores And Contact Frequencies In Pore-C And Parental i8 Hi-C. **a–c**, Unfiltered genome-wide comparison (2,569 matched bins). **d–f**, Filtered genome-wide comparison (2,490 bins). **g–i**, Filtered chromosome 1 comparison (189 bins). Columns show compartment scores, raw counts and balanced counts, respectively. Genome-wide maps were balanced by ICE and chromosome 1 maps by Knight–Ruiz balancing. Color indicates the number of loci or locus pairs per displayed interval. The correlations use the original values before logarithmic display.

**Figure S3:**
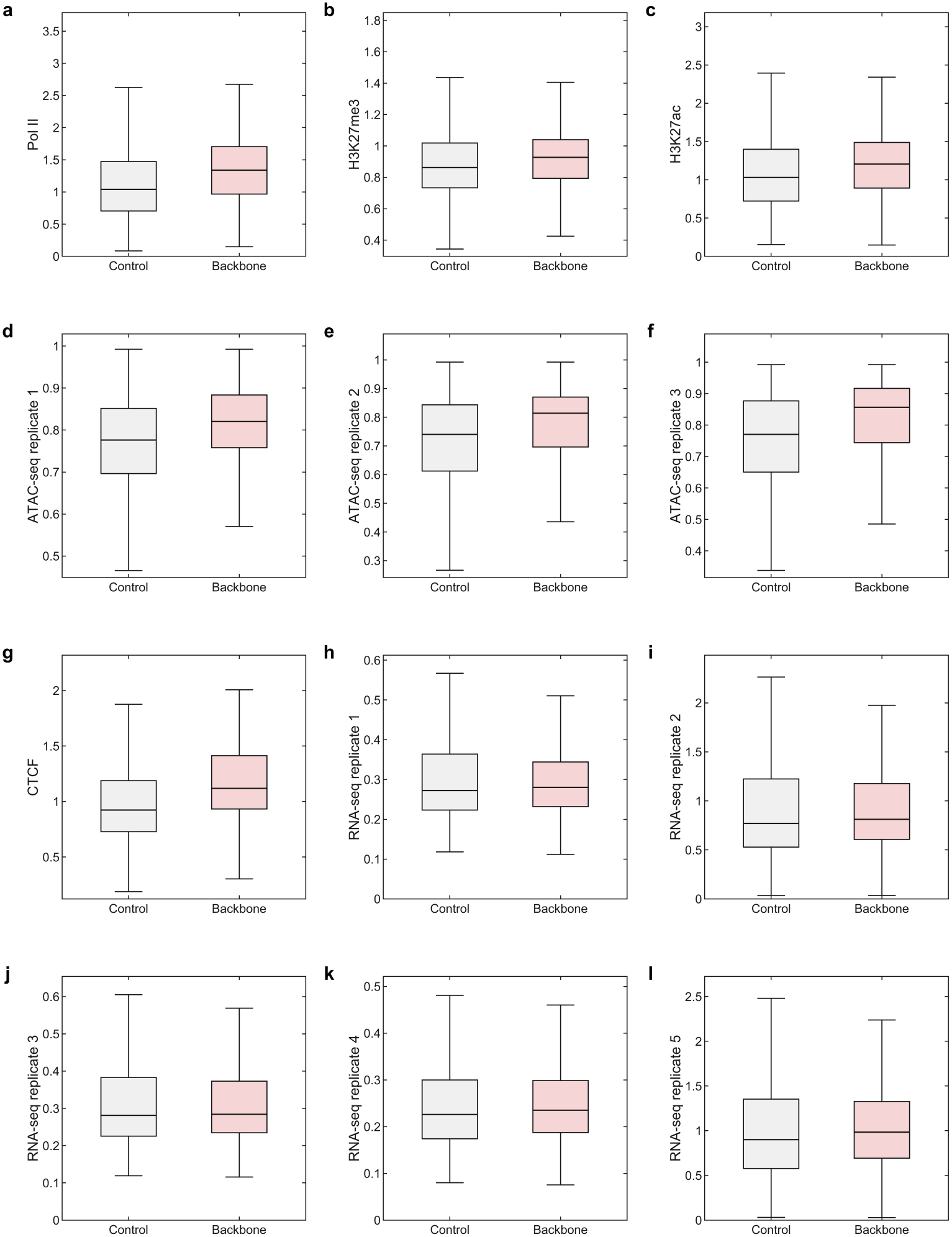
Genomic Annotations Of Inter-Chromosomal Backbone Reads And Matched Controls. **a–c**, Pol II, H3K27me3 and H3K27ac. **d–f**, ATAC-seq replicates 1–3. **g**, CTCF. **h–l**, RNA-seq tracks 1–5. Each comparison uses the same 37,845 pairs. Boxes and whiskers are as in Figure 2. RNA-seq axes show the central distributions through the whiskers. All finite values enter the numerical summaries in Supplementary Table S1.

**Figure S4:**
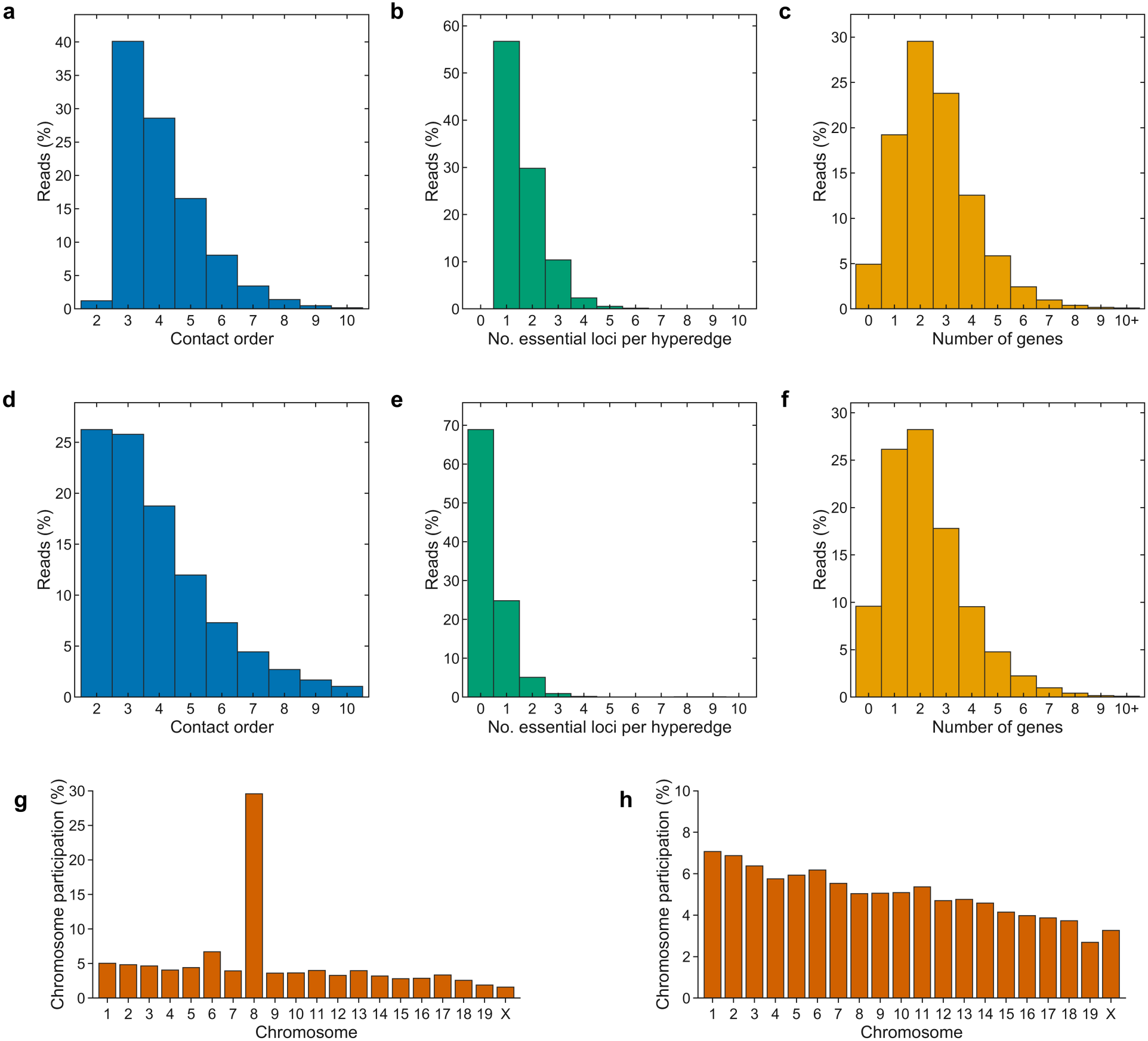
Composition Of The Inter-Chromosomal Backbone. **a–c**, Contact order, number of high-scoring loci and number of annotated genes per backbone read. **d**,**f**, Contact order and annotated gene count, respectively, among all inter-chromosomal reads. The final gene-count bin includes counts of ten or more. **e**, Number of high-scoring loci among inter-chromosomal reads outside the backbone. **g**,**h**, Chromosome participations in the backbone and in all inter-chromosomal reads, respectively. Each participating chromosome is counted once per read. The percentages sum to 100 within each panel, with separate vertical scales.

**Figure S5:**
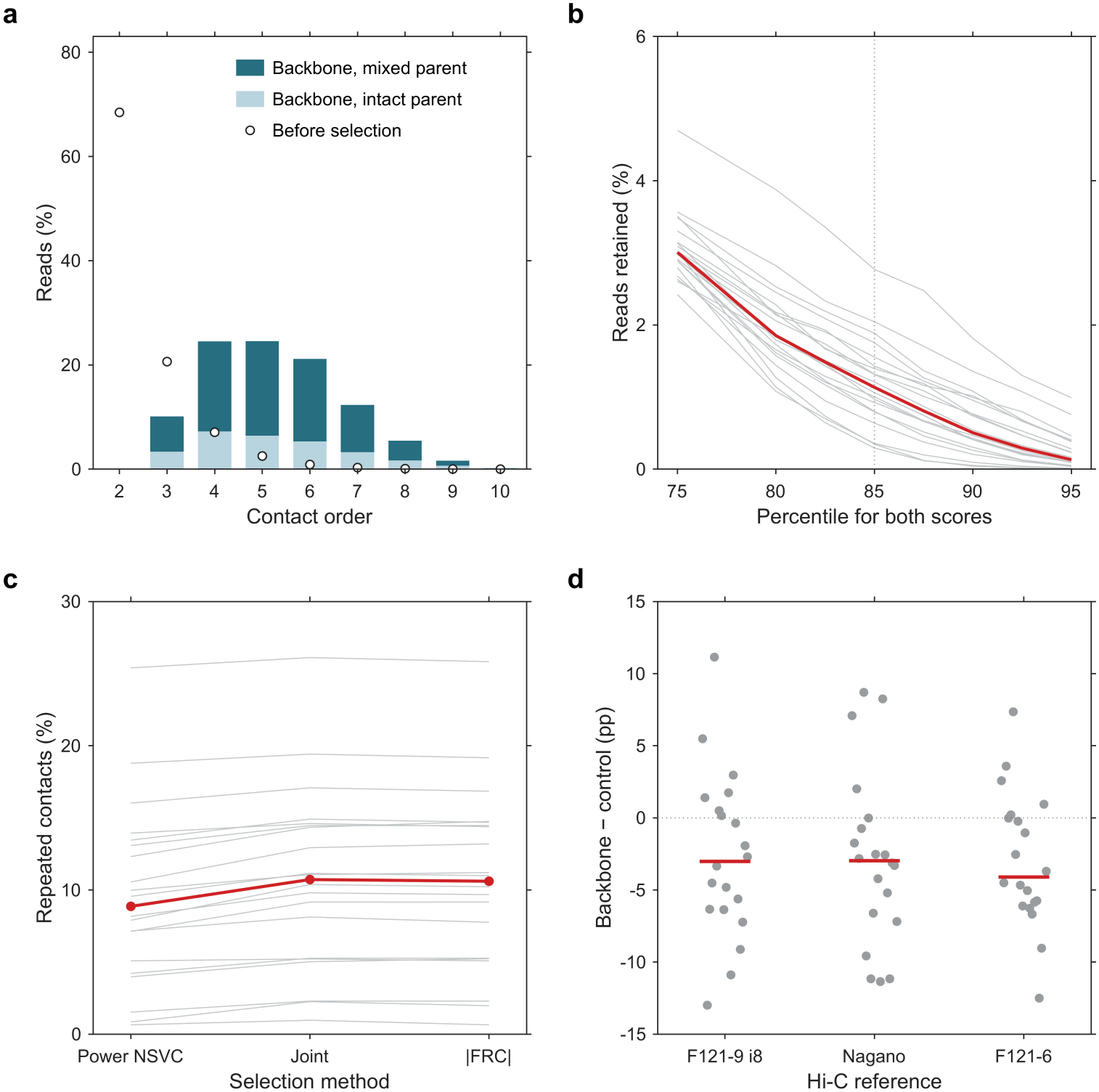
Composition And Selection Of The Cis Backbone. **a**, Contact order among 13,280 selected cis projections, separated by parent class. Open circles show all 1,272,610 projections before selection. Order counts distinct loci on the chromosome. **b**, Percentage of projections retained when the same percentile is used for both thresholds. The dotted line marks the 85th percentile. **c**, Percentage of repeated observations when single-score selections additionally match the joint selection by exact genomic span. **d**, Difference in the percentage of mixed A/B contacts between backbone and controls for three compartment assignments. Gray denotes individual chromosomes and red denotes the median across chromosomes 1–19 and X in **b–d**.

**Figure S6:**
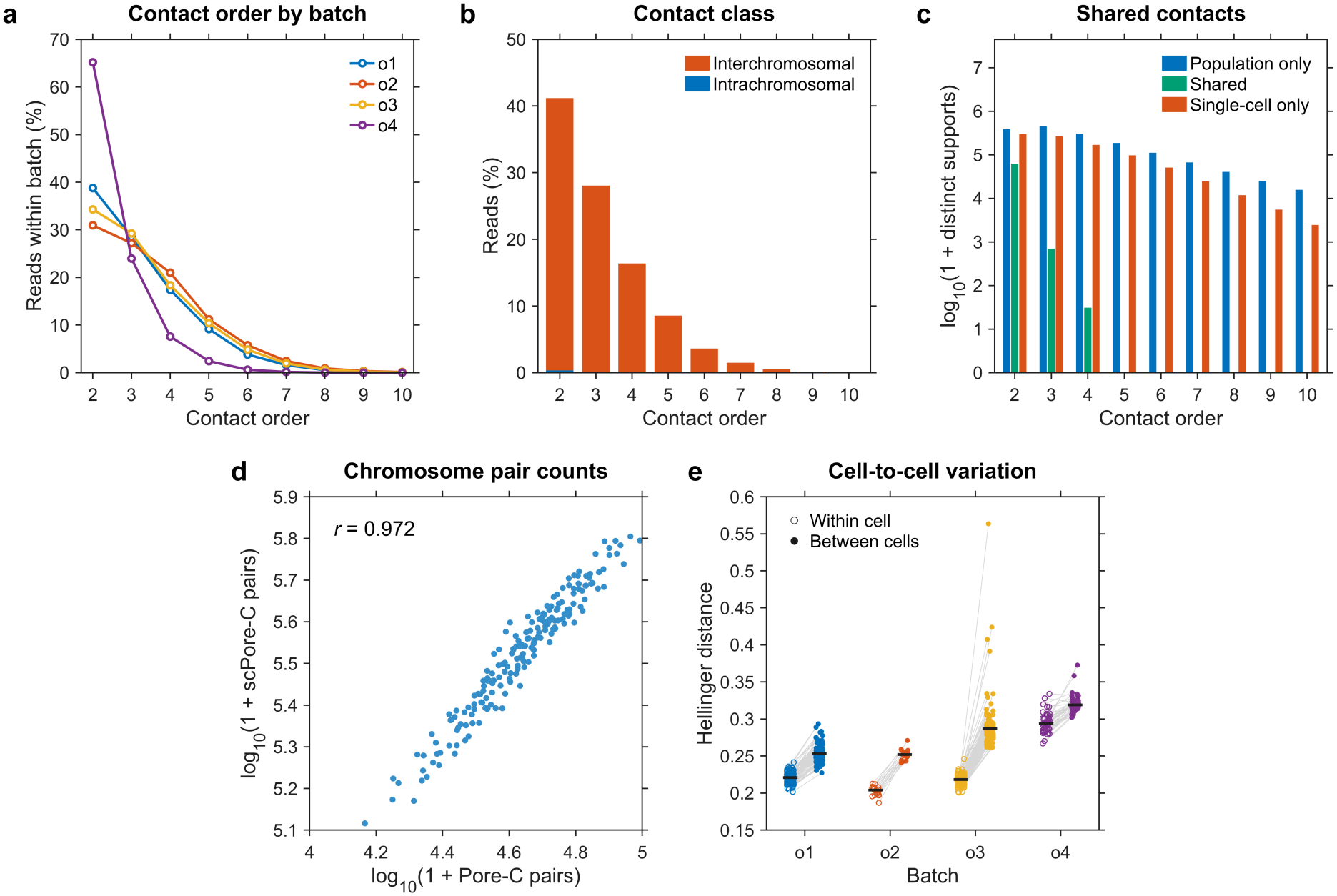
Contact Composition And Variation Among F121-9 Single Cells. **a**, Contact order within each batch. **b**, Inter- and intra-chromosomal reads at each order as percentages of all 16,260,070 reads. **c**, Distinct complete supports observed only in population Pore-C, in both datasets or only in pooled scPore-C. **d**, Counts for 190 chromosome pairs. Pearson *r* was calculated on the displayed log_10_(1 + *C*) values. **e**, Hellinger distances between samples of 456 distinct inter-chromosomal supports from the same cell and from two cells of the same batch. Lines connect the two medians over 50 repetitions for each of 237 eligible cells. Horizontal bars mark batch medians. All panels use observations before augmentation.

**Figure S7:**
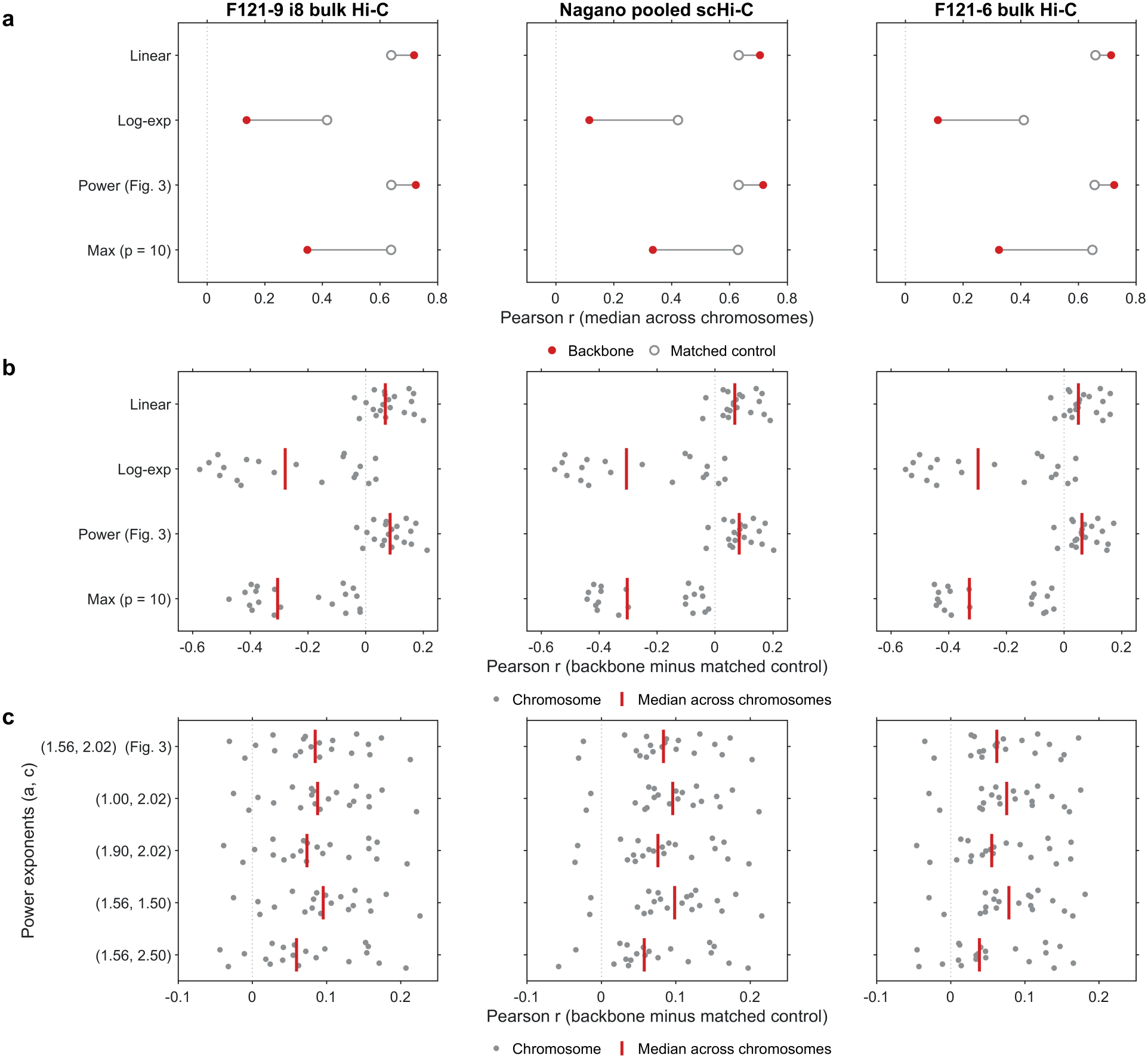
Sensitivity Of Cis Backbone Agreement With Hi-C To The Centrality Function. **a**, Median chromosome-wise Pearson correlations of the selected and matched control maps with each reference. **b**, Paired differences in Pearson *r* for four NSVC functions. **c**, Corresponding differences for five choices of (*a, c*) in the Power function, with *b* = *d* = 0.5. Gray points represent chromosomes and red bars their median. The same 85th-percentile rule was applied to every function. The number and order distribution of selected reads can differ across functions. Controls were matched separately within each selection.

**Figure S8:**
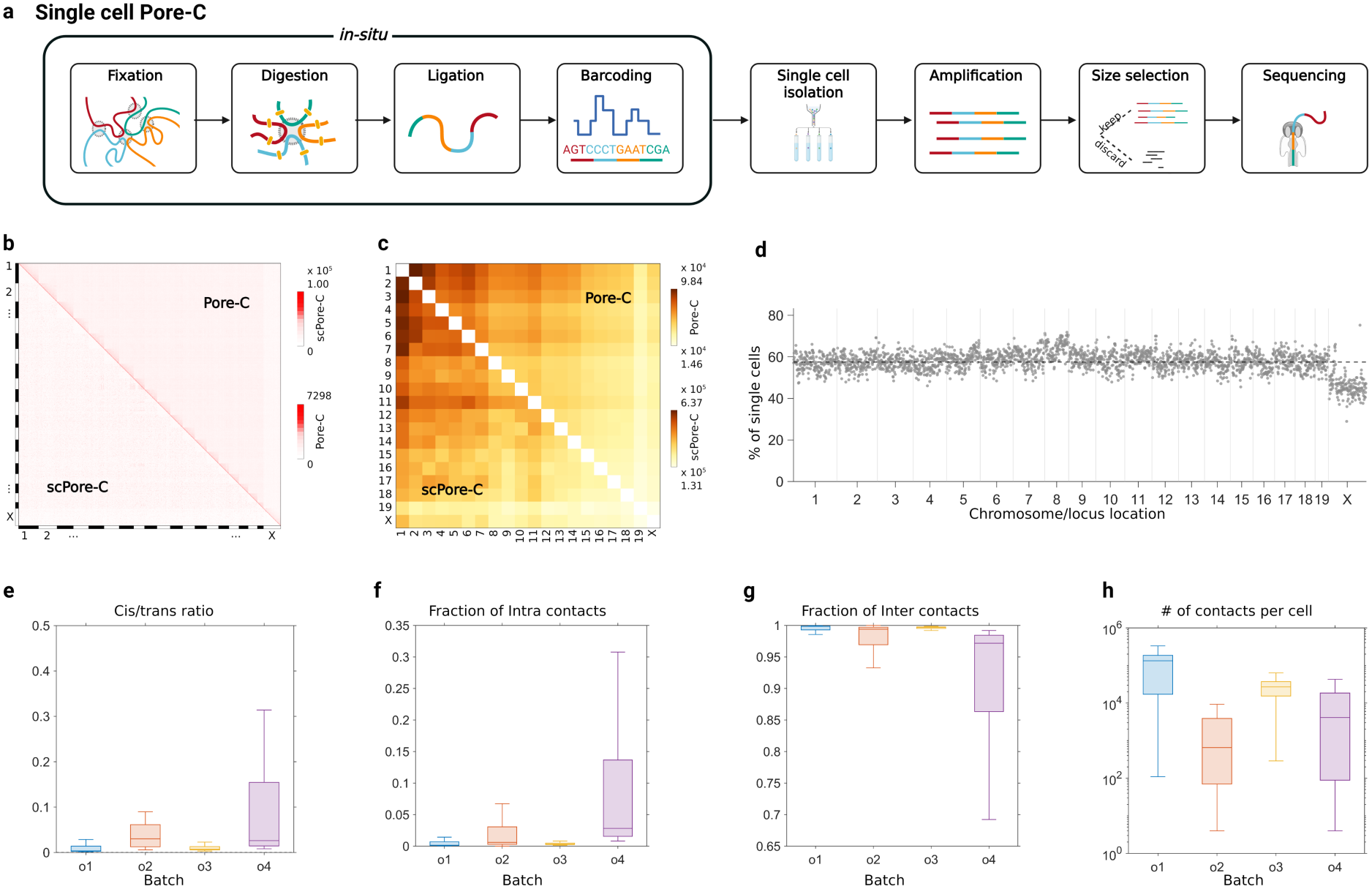
Single-Cell Pore-C In F121-9 mESCs. **a**, Single-cell workflow. **b**,**c**, Population Pore-C (upper) and pooled scPore-C (lower) at 1 Mb and by chromosome pair, respectively. Each half has a separate scale, logarithmic in **b** and linear in **c. d**, Percentage of cells detecting each of the 2,491 loci. The dashed line marks the mean (57.51%). **e**, Cis/trans pair ratio per cell following clique expansion. **f**,**g**, Fractions of reads confined to one chromosome or spanning multiple chromosomes. **h**, Filtered reads per cell. Batches o1–o4 comprise 96, 92, 96 and 96 cells, respectively. Boxplots use the convention in Figure 2. Created in https://BioRender.com (panel **a**).

